# Impact of Variable Population Size on Species Tree and Divergence Time Inference

**DOI:** 10.64898/2026.12.01.770494

**Authors:** Anna A. Nagel, Michael J. Landis

## Abstract

Effective population size varies widely within and between species over time. Despite this, phylogenetic inference programs based on the multispecies coalescent (MSC) assume either a constant population size within each branch of the species tree or across all branches throughout the entire tree. As population sizes are rarely, if ever, constant over long periods of time, this assumption is likely often severely violated. Here, we investigate if and how time-varying populations sizes impact the inference of species tree topology and divergence times under a range of simulation conditions with a variety of methods. With informative datasets, variable population size has minimal impact on the estimation of species tree topology, with particularly for programs with high accuracy including ASTRAL and BPP. Divergence times inferences are only slightly impacted by variable population size with BPP, but the credible intervals become too small in some cases. Forcing BPP to model population size changes along branches where they occurred during simulation produces credible intervals with correct coverage levels. In contrast, PICL and ASTRAL produce divergence time and branch length estimates that are biased, and in an unpredictable manner for ASTRAL, depending on which simulating scenario is considered. Overall, this study suggests that topology inference BPP, ASTRAL, and PICL are robust to variable demography with informative datasets, while MP-EST performs worse. Additionally, BPP is the most robust to variable demography for divergence time or branch length inference, but future work on demographic models may improve performance further and allow non-constant demographic histories to be inferred.

## Introduction

Population sizes are known to vary widely within and between species, ranging orders of magnitude in recent time for some species and at least as much between species (Charlesworth, 2009; Auton et al., 2015). Within populations, this can be driven by factors including climate change, such as glacial cycles, biotic interactions, or dispersal and range expansions (Lorenzen et al., 2011; Mduma et al., 1999; Ripple et al., 2016, and references therein). Population sizes may also vary substantially among closely related species (Kuderna et al., 2023; Phillipsen et al., 2011). For example, populations sizes might differ as divergent species encounter new environments (Frankham, 1997), as their life history traits change (Stearns, 1976), or as a consequence of geographical speciation (Slatkin and Pollack, 2008; Ohta, 1976). Population sizes of pathogens may also vary in response to transmission into new host (Zwart and Elena, 2015), or as infectious disease dynamics play out within and among hosts (Lemey et al., 2006). Such demographic change is frequently studied in the context of population genetics through coalescent-based approaches (reviewed in Nadachowska-Brzyska et al., 2022). Since effective population size predominantly determines the rate of the coalescent, changes in coalescence rates over time can be used to estimate historical effective population sizes and dynamics (Pybus et al., 2000; Li and Durbin, 2011; Ho and Shapiro, 2011).

Despite the widespread agreement that population sizes vary substantially among species and within species over time, multispecies coalescent (MSC) methods, which use coalescent models to infer species relationships and divergence times, make strong assumptions about population sizes. In the most limiting case, all species are assumed to have the same effective population size, at least when estimating branch lengths, and in some case the population size must be pre-specified by the user and is not estimated (Liu et al., 2010; Kubatko et al., 2025). Other methods allow each branch in the species tree to have its own effective population size (Flouri et al., 2018; Douglas et al., 2022). However, no programs allow the effective population size to vary within a species through time.

That said, theory shows that effective population size is equivalent to the harmonic mean of fluctuating population sizes across generations (Wright, 1938), provided the fluctuations are not autocorrelated (Iizuka, 2001). Thus, it may be expected that MSC programs would behave as if branches with non-constant population sizes had a different time-averaged effective population size. However, coalescent-based information about demography decreases going back in time, as fewer and fewer lineages within a population have not coalesced. Older demographic changes therefore may minimally impact the patterns of genetic variation observed at the present, and thus minimally impact inference, whereas more recent changes may leave more signal in the data. It may also be that, within an MSC framework, the timing, duration, and intensity of historical changes in population size, leave detectable coalescent patterns at deeper timescales that impact on species tree estimation (Maddison, 1997; Mendes et al., 2016) that are not apparent in single-population studies.

There are practical and theoretical reasons MSC inference methods do not model population size variation over time and among species. Practically speaking, it is easier to develop and use methods that assume either a constant population size for each species or for the entire tree. Accounting for time-varying population sizes would require a scoring function to evaluate model fit (e.g. a new likelihood function), and new methods to fit models (e.g. Markov chain Monte Carlo proposals). There may also be theoretical limitations in the ability for MSC to infer demographic change on long time scales. This is due to the fact that once all lineages coalesce within a population, there is no more information in the data about population size for older times. As such, even if programs existed to infer time variable population sizes in a MSC framework, they would likely only improve the accuracy of population size and species tree inferences in some cases.

The relevance of population size to coalescent parameter estimation, and the lack of MSC methods that model time-varying population sizes, prompts the question: does assuming time-constant population sizes bias species tree estimation? It is clear that population sizes might be inadequately estimated when population size change is directly underspecified by the model, but it less clear if and how such underspecification would indirectly impact divergence time and topology inference. In addition, failure to model time-varying population size may differentially impact programs based on the underlying assumptions and inputs of the methods. Some methods, such as BPP and StarBeast, take a fully Bayesian approach to MSC (Flouri et al., 2018; Douglas et al., 2022). These Bayesian approaches use the full likelihood of the data to jointly infer gene trees and species trees, explicitly taking into account the uncertainty of the gene trees. Two-step methods such as ASTRAL and MP-EST, alternatively, take pre-estimated distributions of gene trees as input, and then break the gene trees into quartets or triplets to infer the species tree (Zhang et al., 2025; Liu et al., 2010). The pre-estimated gene trees are typically obtained using maximum likelihood methods such as RAxML-NG or IQ-Tree (Kozlov et al., 2019; Wong et al., 2026). Most two-step methods, however, ignore topological uncertainty and branch lengths among gene trees, at least in their original implementations. Despite this, two-step methods are much more computationally efficient than fully Bayesian methods and can handle much larger datasets, but perform worse for difficult inference problems (Shi and Yang, 2018; Zhu and Höhna, 2025). Site-pattern methods, such as SNAPP, SVDQUARTETS and PICL, do not explicitly process or represent gene trees during inference, but instead use patterns of genetic variation across unlinked sites to estimate the species tree (Bryant et al., 2012; Chifman and Kubatko, 2014; Kubatko et al., 2025). MSC methods also differ in the amount of data they can process. Some methods, such as MP-EST, only allow a single sample for each species, whereas others allow multiple samples per species. On the other hand, exact Bayesian methods such as BPP allow multiple samples per species but are generally too slow to analyze larger numbers of species (*>*20), whereas approximating two-step approaches such as ASTRAL can analyze handle hundreds of species.

There are several ways demographic change may impact the relative performance of MSC methods. Effective population size for contemporary species can only be estimated if there are multiple samples from the species (e.g. Rannala and Yang, 2003). If there is only one sample per species, no coalescent events can occur until the common ancestor to two species. Thus, variable population size in tip branches should only impact analyses with multiple sequences per species. Demographic change should also alter the distribution of branch lengths in gene trees. For example, strong bottlenecks can lead to star-like gene trees (Slatkin and Hudson, 1991). This may more negatively affect two-step methods that treat the gene tree topology as known versus those that do not, since short branch lengths lead to more uncertain gene tree topologies. However, by definition, bottlenecks reduce the population size, and should thus decrease the chance of incomplete lineage sorting (ILS), which may make the inference problem easier (Hudson, 1983). Divergence time estimation with full Bayesian inference depends on the bound set by the minimum coalescence time (e.g Rannala et al., 2020), which may be less sensitive to variable population sizes than methods that rely on the distribution of site patterns or branch lengths. However, divergence times are often strongly correlated with effective population sizes, so it is possible that biased population sizes will, in turn, bias divergence time inference (Rannala and Yang, 2003). Variable population size may also impact the accuracy of the credible and confidence intervals for time and the credible sets for topology.

Here we investigate the impact of time-varying population size on species tree topology, divergence time, and branch length inference with MSC-based methods under a wide range of simulation conditions. We compare the performance of several types of methods, including full Bayesian inference, two-step, and site-based approaches. We find general differences in method performance independent of the demographic model and across methods based on the demographic models. We show that correctly specifying the population model can improve inferences in some cases, although general methods are not available.

## Results

The impact of variable population sizes within species on species tree topology and divergence time estimation was investigated in a simulation study. Data were generated under a MSC model assuming four alternative species trees with different topologies and branch lengths (Fig. 1). All species trees containing one outgroup species and five ingroup species. Two trees were used for topology inference (Fig. 1a and b) and the other two trees were used for divergence time estimation (Fig. 1c and d). The trees also differed in whether they had balanced (Fig. 1a and c) or unbalanced (Fig. 1b and d) topological relationships among species. Data were also simulated under alternative demographic models (Fig. 2). One set of simulations had a constant population size throughout the entire tree (Fig. 2a). In another four sets of simulations, one internal and one terminal branch had a variable population size. This included simulations with a exponential increase in population size followed by a period of constant population size where the minimum (Fig.2b) or maximum population size (Fig. 2c) was equal to the population size in the rest of the tree. The difference between the smallest and largest population size within the branch was two orders of magnitude (see Methods). Piecewise constant simulations were also included where the population size in the middle of the branch was either an order of magnitude smaller (Fig. 2d) or larger (Fig. 2e) than the rest of the tree (see Methods). The simulations with a smaller minimum population size in comparison to the rest of the tree are referred to as the smaller population simulations (Fig. 2b and d). Likewise, the simulations with a larger maximum population size relative to the background population size are referred to as the larger population simulations (Fig. 2c and e). The number of loci, samples, and mutation-scaled effective population size, *θ*, were also varied to explore how modeling error responded to different amounts of statistical power (see Methods). The divergence times, *τ*, were specified in expected number of mutations. Note that some of the MSC literature refers to this as substitutions units or expected number of substitutions. Since differences are not assumed to be fixed within a species, we refer to mutations to avoid confusion with definitions of substitution that require fixation. The species tree branch lengths were scaled by the baseline *θ* for the simulation. This could be interpreted as using a region of the genome with a different mutation rate (see Methods), which would change the divergence time in expected number of mutations but not the absolute divergence times.

**Figure 1.**
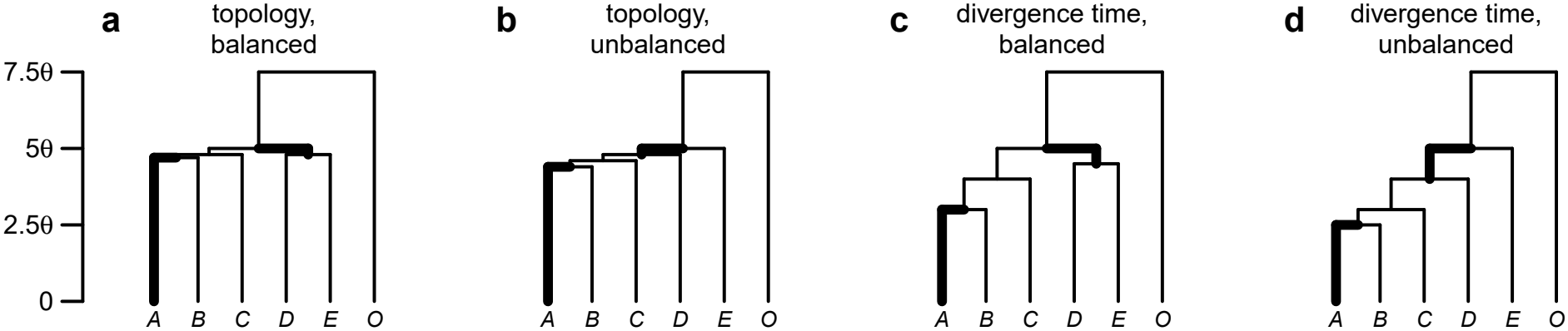
Species trees used for simulation. (a) and (b) show the phylogenies used to simulate the datasets for topology inference and (c) and (d) show the the phylogenies used for simulation for the datasets for divergence time inference. Bold branches indicate branches that do *not* have a constant population sizes for the exponential growth and piecewise constant simulations. Divergence times are referred to as *τ* with the descendants as subscripts. These are in units of expected number of mutations. For tree (a), *τ*_*AB*_ = 4.7*θ, τ*_*ABC*_ = 4.8*θ, τ*_*DE*_ = 4.8*θ, τ*_*ABCDE*_ = 5*θ, τ*_*ABCDEO*_ = 7.5*θ*. For tree (b), *τ*_*AB*_ = 4.4*θ, τ*_*ABC*_ = 4.6*θ, τ*_*ABCD*_ = 4.8*θ, τ*_*ABCDE*_ = 5.0*θ, τ*_*ABCDEO*_ = 7.5*θ*. For tree (c), *τ*_*AB*_ = 3*θ, τ*_*ABC*_ = 4*θ, τ*_*DE*_ = 4.5*θ, τ*_*ABCDE*_ = 5*θ, τ*_*ABCDEO*_ = 7.5*θ*. For tree (d), *τ*_*AB*_ = 2.5*θ, τ*_*ABC*_ = 3*θ, τ*_*ABCD*_ = 4*θ, τ*_*ABCDE*_ = 5*θ, τ*_*ABCDEO*_ = 7.5*θ. θ* refers to the value used for the branches where it is constant. The *θ*s used were 0.01 and 0.0025 (see Methods).

**Figure 2.**
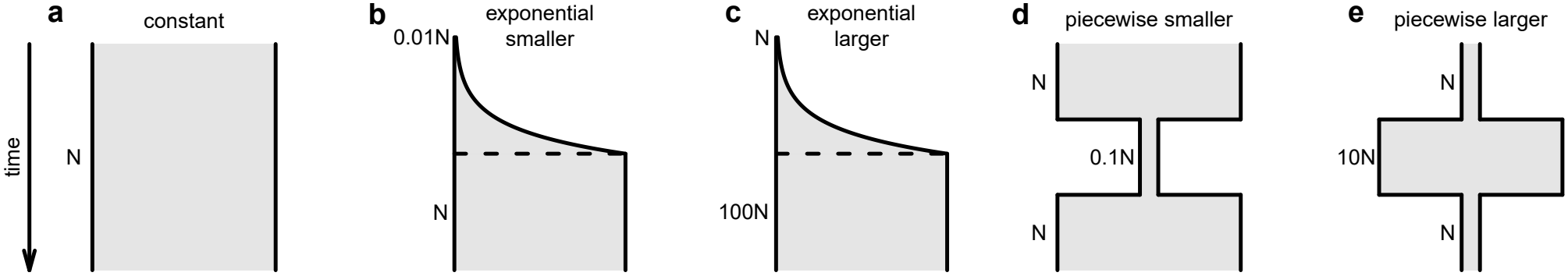
Demographic models used for simulation. Each figure shows the demographic models for the branches that may have non-constant population size (bold branches in Fig. 1).The population size is shown in the typical fashion in which MSC trees are drawn, where the width of the branch shows the population size. Older times are at the top of the branch, and younger times are at the bottom. (a) shows the constant population size model. (b) show the exponential-smaller demographic model. The population starts at 1% of the population size of the baseline population size and grows exponentially to the baseline size. The exponential growth phase lasts half the duration of the branch. After this, the population size is constant. (c) shows the exponential-larger model. This is similar to (b) except the population starts at the baseline population size and grows 100 times the baseline. (d) shows the piecewise-smaller demographic model. The population size is the baseline size for the first and last third of the branch and an order of magnitude smaller for the middle third. (e) show the piecewise-larger demographic model. This is similar to (d) except the middle third of the branch is an order of magnitude larger than the baseline population size. The figures are not drawn to scale.

To confirm the demographic models gave different distributions of gene trees, the Robinson-Foulds (RF) distances between the simulated gene trees and species trees were compared (Robinson and Foulds, 1981). Species tree inference was performed with recent versions of ASTRAL, MP-EST, BPP, and PICL (versions provided in Methods). PICL assumes that *θ* is known and analyses were run both using the true baseline *θ* and first inferring *θ*. Performance across methods was compared with RF distances to the true tree. Divergence times were inferred with BPP, PICL, and BASEML, and branch lengths were inferred using CASTLES in ASTRAL using the true species tree topology for all methods. Additionally, ghost populations were used to improvise, but correctly specify, piecewise constant models in BPP for divergence time inference (see Methods). Divergence time inference methods were assessed by comparing the inferred times to the true times and the proportion the replicates where the true time was in the 95% credible intervals for BPP, known as coverage. For BPP, the mean divergence time was used as a point estimate.

## Gene tree distributions

The distribution of RF distances between the true gene trees and the species tree varied for the different demographic scenarios (Fig 3). For the larger population size simulations, RF distributions shifted toward higher values. For smaller population size simulations, RF distributions shifted toward lower values. As expected, this pattern was independent of the value of *θ* (Fig. S2 and S3) since the species tree branch lengths were scaled by *θ*. Although the proportion of gene trees with a given RF distance varied by species tree topology, the patterns were generally similar for both the balanced and unbalanced topologies (Fig. S2 and S3). The RF distances were smaller on average for the simulations for the divergence time inference compared to topological inference due to the longer internal branch lengths for the divergence time simulations (Fig. 3).

**Figure 3.**
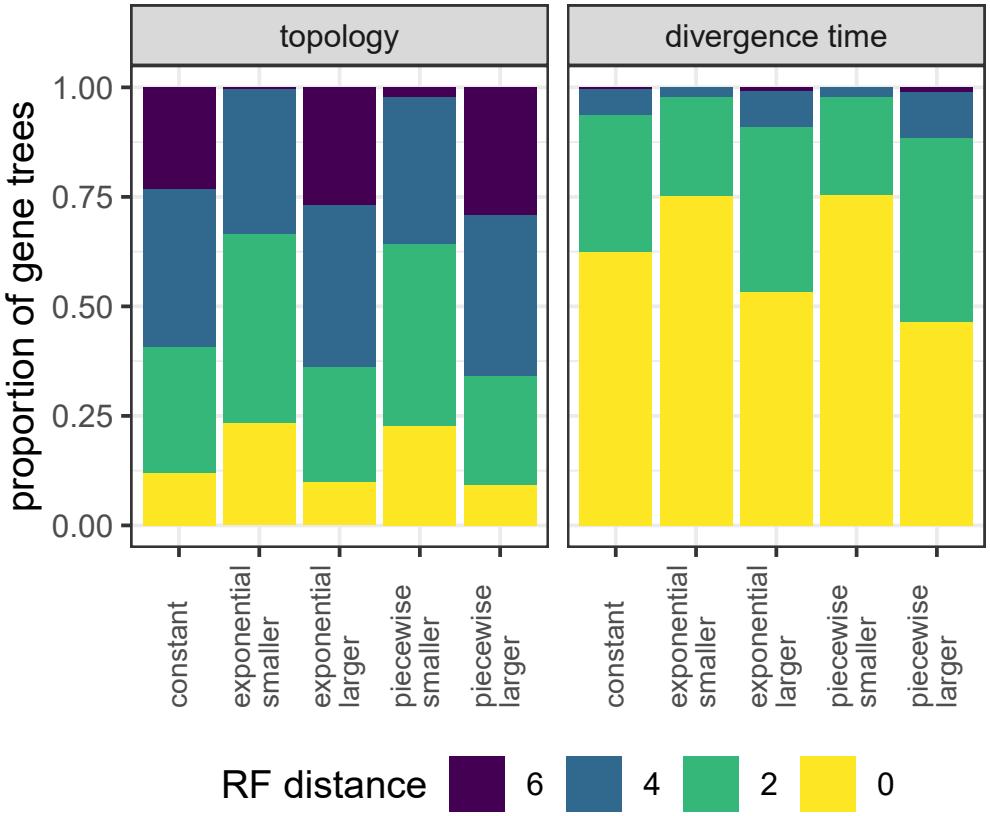
Distribution of RF distances between the simulated gene trees and the species tree with 1 sample from each species. The topology panel combines the simulations on trees (a) and (b) in Fig. 1. The divergence time panel combines the simulations on trees (c) and (d) in Fig. 1. The simulations for the two values of *θ* were also combined. The distributions separated by *θ* and the tree topology are shown in Figs. S2 and S3. The outgroup was included when calculating RF distances.

## Species tree inference

### Single sample per species

The accuracy of species tree topology inference varied substantially across methods and simulations conditions (Fig. 4). With the smallest datasets (40 loci, 20,000 sites, and 1 sample per species) and smaller *θ*, all methods had difficulty inferring the correct topology, especially for the balanced tree topology (Fig. 4a). In this case, tree topology was inferred accurately most often for the smaller populations size demographic models. Decreases in population size reduced the chance of incomplete lineage sorting (e.g. Fig. 3), which effectively made the inference problem easier. For the balanced tree topology, all methods generally performed better with a larger *θ*. Methods tended to infer topology more accurately on the unbalanced tree topology and the demographic models had a weaker impact on accuracy in this case. ASTRAL inferred the correct topology 100% of the time for the largest dataset with the higher *θ* on the unbalanced tree out of 250 datasets. For the same datasets, BPP only inferred one topology incorrectly and one dataset was removed due to lack of convergence. PICL and MP-EST inferred 6 and 55 topologies incorrectly, respectively. Across all methods, performance improved going from 40 to 160 loci, independent of topology, *θ*, or the demographic model.

**Figure 4.**
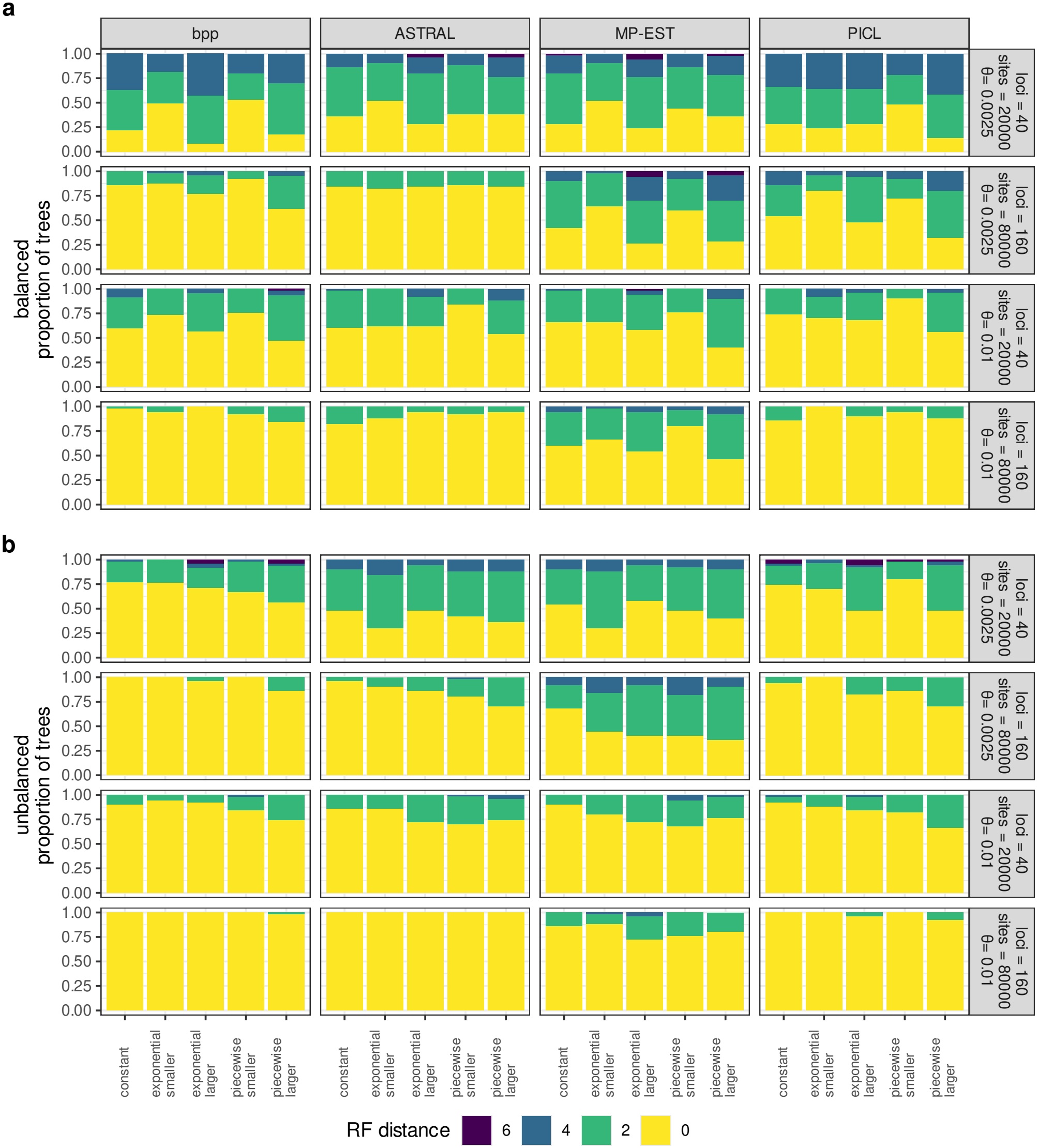
The distribution of RF distances between true and inferred trees for datasets with one sample per species. The results for balanced and unbalanced trees are shown in panels (a) and (b), respectively. Each column shows an inference method and each row shows a distinct combination of the number of loci and sites and *θ*. Every site was independent for the PICL analyses conditional on the species tree, so the number of loci listed does not apply. Within a single panel, each of the five demographic simulations scenarios are shown in a separate stacked bar plot. Each stacked bar plot has 50 replicate datasets, except for BPP where some datasets were removed due to lack of convergence. The same datasets were used for ASTRAL, BPP, and MP-EST. The outgroup was included when calculating the RF distances.

Overall, BPP, ASTRAL and PICL had similar accuracy for species tree topology inference while MP-EST was somewhat less accurate, especially with more informative dataset (more loci, larger *θ*). While the demographic models did impact accuracy for less informative datasets, the impact was relatively small for the most informative datasets for ASTRAL and BPP. However, even the most informative datasets showed a pattern of more accurate inferences for the smaller population size demographic models, but with less accurate inferences for large population size models with MP-EST and PICL. For BPP, the coverage for topology, or proportion of replicates where the true tree was in the 95% credible set, was typically close to 0.95 (Table S1).

### Multiple samples per species

The patterns seen for species tree topology inference with a single sample per species were generally similar with multiple samples per species (Fig. 4 and S4). With multiple samples, inferences were most accurate with more loci and larger *θ* (Fig. S4). The demographic models had more of an impact on accuracy of topology inference on the balanced tree than on the unbalanced tree.

With a correctly specified model (constant population size), adding samples to BPP improved the proportion of datasets where the maximum *a posteriori* (MAP) tree (i.e. the tree with the maximum marginal posterior probability) was the correct topology (Fig. 4 and S4). With the misspecified demographic models (i.e. piecewise constant and exponential), adding samples still generally improved results, but there were a few cases with the larger demographic models where slightly fewer (*∼*2%) inferred topologies were correct with more samples. As with 1 sample per species, the coverage for topology was usually close to 95% (Table S1). With multiple samples, in a few cases with 40 loci, the coverage was substantially lower for some of the larger demographic models. This likely reflects the low prior probability of any one tree topology (1/105), and the low amount of information about the topology in the data.

Additional samples for the constant population size model worsened topology inferences in ASTRAL in terms of the RF distance to the true tree for datasets with the smaller *θ* and the constant demographic model. With the larger *θ*, sometimes inferences improved and sometimes they worsened. Similarly when the model was misspecified (i.e. non-constant population size), additional samples often appeared to be detrimental, sometimes decreasing the proportion correct by up to 0.26. However, whether the proportion of correctly inferred topologies increased or decreased with more samples was somewhat idiosyncratic.

There was no obvious relationship between more samples per species and topological accuracy when using PICL. Similar to ASTRAL, the proportion of topologies that were correctly inferred sometimes increased and sometimes decreased. First inferring *θ* and using the inferred value for PICL produced results with similar accuracy to the PICL analyses when using the true value of *θ* (for the branches that have a constant population size), sometimes increasing the proportion of correctly inferred topologies and sometimes decreasing it (Fig. S4). However, sometimes up to 0.12 greater proportion of the topologies were incorrect with more samples.

## Divergence time and branch length inference

### Divergence time estimates

#### Single sample per species

With a single sample per species, the mean divergence times estimates for BPP tended to be accurately estimated across simulation conditions, though there was a small bias in some cases (Fig. 5). Increasing the number of loci reduced the variance of the point estimates. With the largest datasets (160 loci) and larger *θ* for the unbalanced tree, the age of node ABCD was always overestimated for the exponential-smaller model and usually overestimated for the piecewise-smaller model (92% of the inferences) (Fig. 5b). Conversely, the node age of ABCD was usually underestimated for the piecewise-larger and exponential-larger models (98% and 82% of the inferences, respectively). The demographic models had less clear of an impact on divergence time inference on the balanced tree (Fig. 5a).

**Figure 5.**
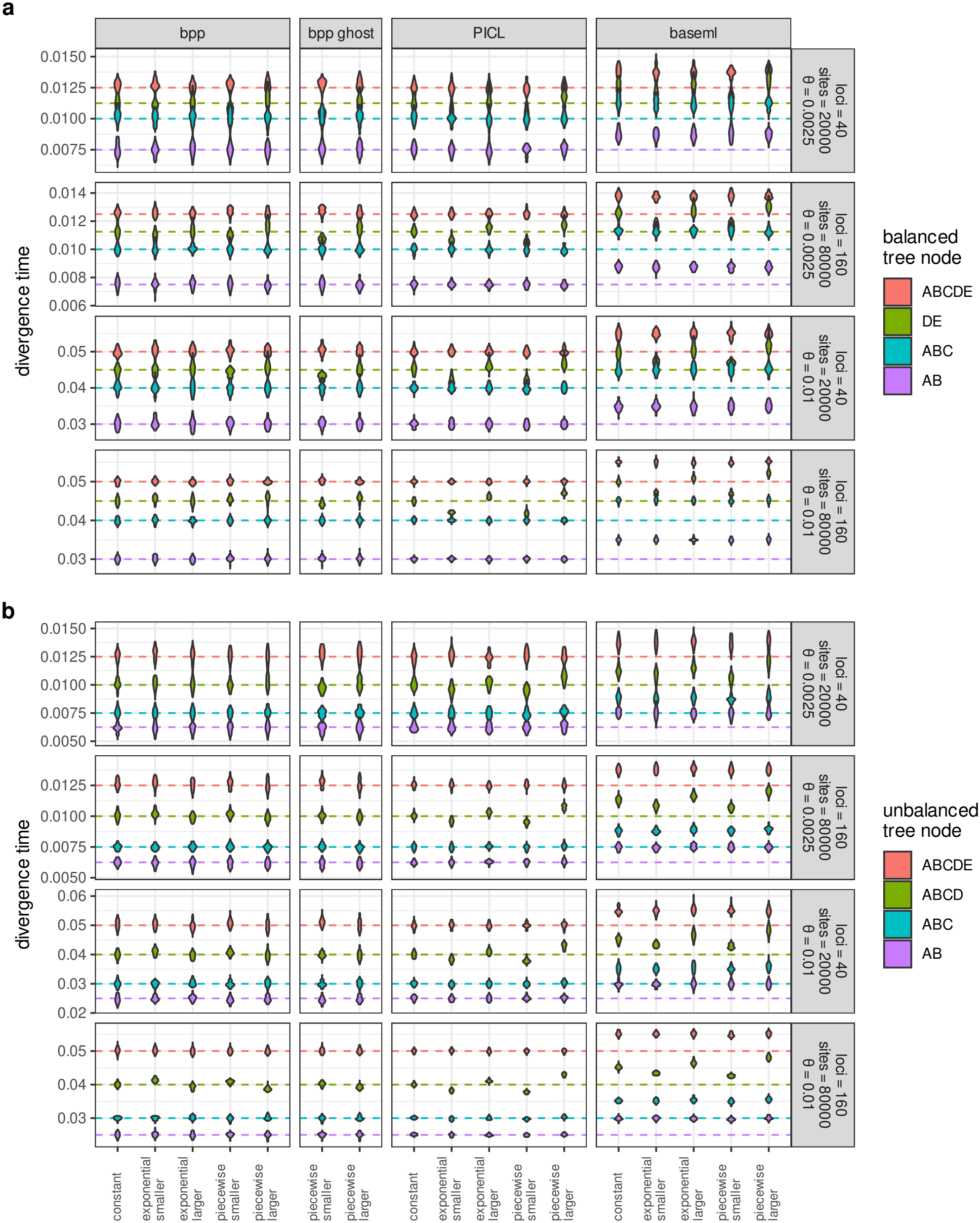
Divergence time estimates with 1 sample for each species for the (a) balanced and (b) unbalanced species tree. Each column shows an inference method. Each row shows a combination of number of loci, number of sites, and *θ*. For the PICL datasets, all sites are conditionally independent, so the number of loci listed does not apply. Within a panel, the five demographic models are shown along the x-axis. The divergence times are shown on the y-axis. They are in expected number of mutations, and were scaled by the baseline *θ* for the tree. Note that the y-axis limits do not extend to zero in the plots. The colors show each of the four nodes in a given tree. The dashed lines show the true values. Each data point in the violin plots is a replicate, with 50 replicates per violin plot except in cases where a small number of MCMCs were removed due to lack of convergence for BPP. For BPP, the mean from the posterior distribution was used as a point estimate of divergence time. Note that some of the BPP ghost population analyses did not converge, but are still included in the figure (see Methods). The same datasets were used for all methods except PICL.

When using BPP, point estimates for divergence time were similar whether using the correctly specified piecewise-smaller and piecewise-larger demographic models or the misspecified constant model (Fig. 5). With ghost populations, the node age of ABCD was overestimated (i.e. the point estimate was above the true value) less frequently with the piecewise-larger demographic model in comparison to the BPP analyses without ghost populations. Similarly, the node age of ABCD was underestimated less frequently with the piecewise-smaller demographic model. However, in both cases the absolute difference in node age estimates of ABCD were relatively small. However, the age of DE was underestimated more frequently for the piecewise-smaller demographic model when including ghost populations (Fig. 5a). This was possibly due to the prior, as the rank-ordered node ages in BPP have a uniform Dirichlet prior conditional on the root age (Yang and Rannala, 2010), and thus changes when additional internal nodes are added to a given tree. In particular, the prior mean on the node age of DE is younger for the ghost population analyses than the other BPP analyses. However, many of the ghost population analyses did not converge and these results should be interpreted with caution (see Methods).

PICL tended to infer the node ages accurately when the demographic model was correctly specified (i.e. the constant demographic model) and for branches that had the model correctly specified (i.e. branches with constant population size). However, the node age of DE in the balanced tree was underestimated for the smaller demographic models and overestimated for the larger demographic models (Fig. 5a). The bias was substantial for the most informative datasets (80,000 sites with *θ* = 0.01). Similarly, the age of node ABCD was underestimated with the smaller demographic models and overestimated for the larger demographic models for the unbalanced tree (Fig. 5b). More sites reduced the variances in the estimates across replicates.

BASEML was only used to infer divergence times with a single sample per species. Divergence times from BASEML were biased to be too old for all simulation conditions and consistently more biased than the MSC based methods (Fig. 5), which is consistent with the fact the method is not based on the MSC. For the nodes with non-constant population sizes (i.e. node ABCD in the unbalanced tree and node DE in the balanced tree), the bias was smaller with the smaller demographic models compared to the constant model. For these nodes, the bias was larger for the larger population models.

#### Multiple samples per species

Divergence time inference with BPP were generally similar with multiple samples per species as compared to a single sample per species (Fig. 5 and 6). However, the divergence time of AB was impacted by the demographic model with 8 samples in the largest datasets (160 loci), with the divergence time estimated to be too young for the piecewise-larger model in over 90% of the replicates, independent of *θ* and topology (Fig. 6). The smaller demographic models had a less obvious impact on the divergence time of AB.

**Figure 6.**
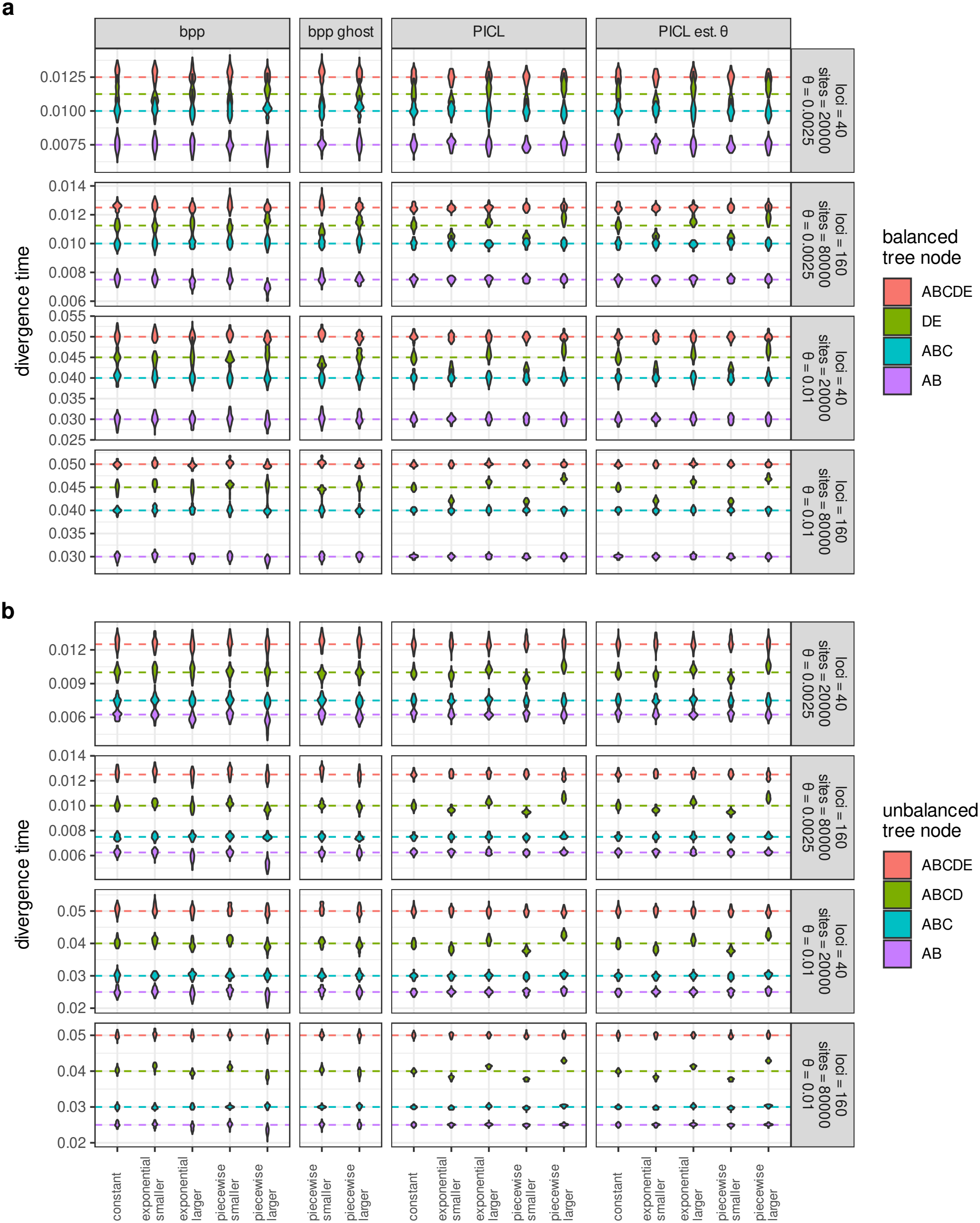
Divergence time estimates with 8 samples for each species for the (a) balanced and (b) unbalanced species tree. Each column shows an inference method. PICL est. *θ* refers to the analyses where *θ* was first estimated from the sequence data and treated as known, as opposed to using the true simulation value. Each row shows a combination of number of loci, number of sites, and *θ*. The sites are all conditionally independent in the PICL and PICL est. *θ* datasets, so the number of loci does not apply. Within a panel, the five demographic models are shown along the x-axis. The y-axis shows the divergence times in expected number of mutations. The divergence times were scaled by the baseline *θ* for each dataset, so the y-axis limits are different in the top two rows and bottom two rows in each subfigure. Note that the y-axis limits do not extend to zero in the plot. The colors show each of the four nodes in a given tree. The dashed lines show the true node ages. Each data point in the violin plots is a replicate, with 50 replicates per violin plot except in cases were a few MCMCs where removed due to lack of convergence for BPP. For BPP, the posterior mean was used as a point estimate of divergence time. Note that many of the BPP ghost population analyses did not fully converge, but are included in the figure (see Methods).

The divergence time estimates using ghost populations in BPP were very similar to the inferences with piecewise constant model misspecified in BPP with 8 samples per species (Fig. 6). However, the age of AB was not consistently underestimated with the piecewise-larger demographic model. However, many of the ghost population analyses did not converge and results should be interpreted with caution (see Methods).

The divergence time inferences with PICL were very similar with 1 sample and with 8 samples (Fig. 5 and 6). Divergence time estimates under PICL were also similar regardless of whether it used the true value of *θ* corresponding to the branches with constant population sizes, or whether it pre-estimated *θ* from the data.

### Coverage

The probability the true divergence time estimates were in the 95% credible interval, also known as the coverage probability, should be close to 0.95 when model assumptions are not violated. For smaller datasets, a difference between the priors and the true simulation values may cause some deviation. For the BPP analyses, the coverage was usually close to 0.95 for the balanced tree, except for nodes AB in the largest datasets (160 loci and 8 samples) with the piecewise-larger demographic model (Fig. 7). For the unbalanced datasets with misspecified demographic models, in many cases the coverage was much lower than 0.95 for nodes AB when there were multiple samples per species and ABCD independent of the number of samples. In particular, the coverages were low for the datasets with 160 loci with *θ* = 0.01 and for the datasets with 160 loci, 8 samples, and *θ* = 0.0025. The coverages tended to be worse for the piecewise-larger and exponential-smaller models than the piecewise-smaller or exponential-larger model. The coverages were much closer to 0.95 for the ghost population analyses, where the model was correctly specified (Fig. 7). This may be due to wider credible intervals (increased uncertainty) for the divergence time estimates with ghost populations as well as a smaller bias in the estimates themselves (Fig. S5). However, the ghost population results should be interpreted cautiously as many MCMCs displayed mixing issues, particularly with 8 samples per species.

**Figure 7.**
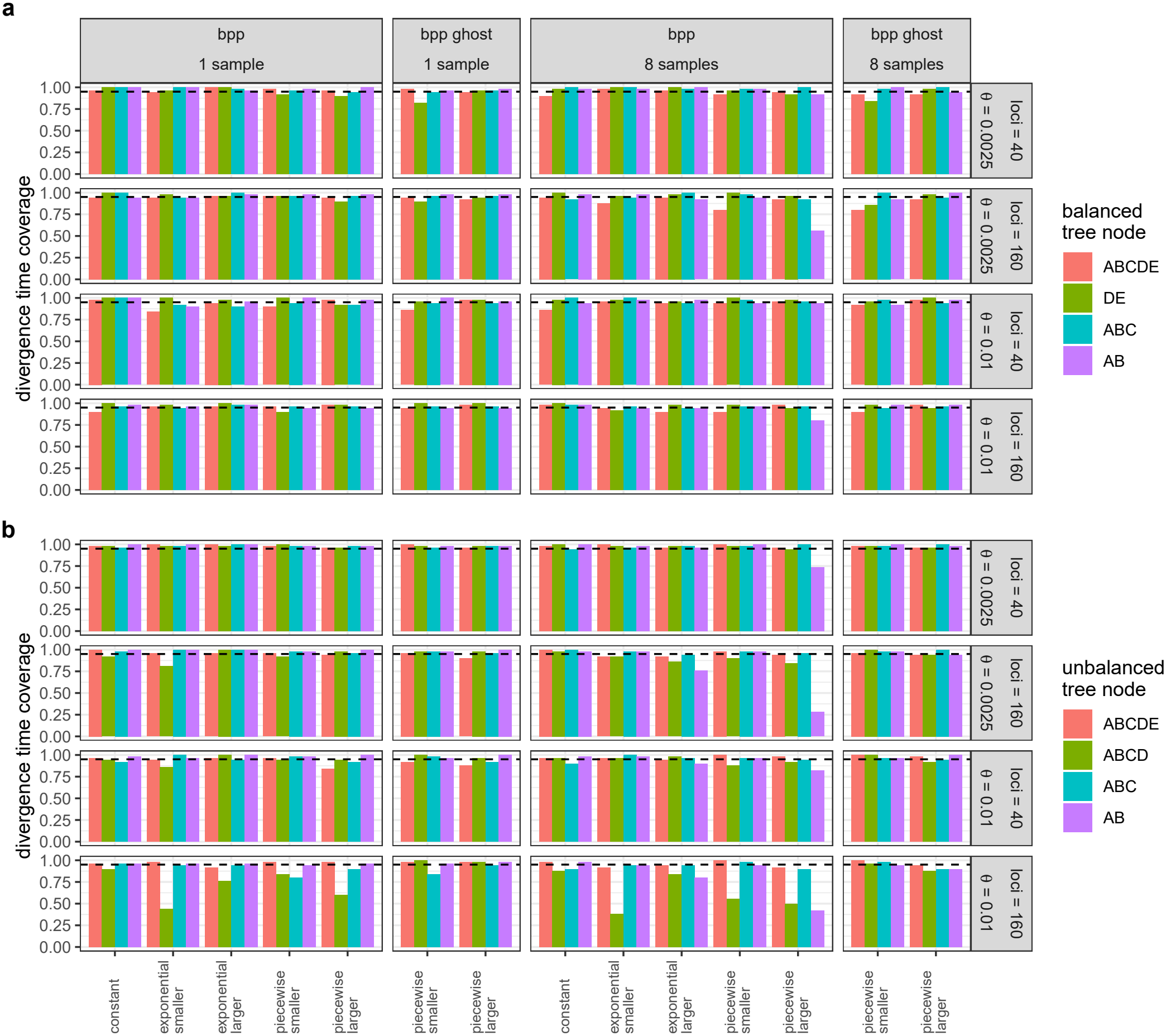
Divergence time coverage for the (a) balanced and (b) unbalanced tree topology. The y-axis shows the proportion of replicate simulations where the true divergence time was in the 95% credible interval. The x-axis shows each of the demographic models. Each color corresponds to a different node in the tree. Each column shows the number of samples and the method. Each row shows a combination of the number of loci and *θ*. The dashed line shows 0.95. Note that many of the BPP analyses with ghost populations did not converge, but are included in the figure nonetheless (see Methods).

### Branch length estimates

The original ASTRAL method does not estimate ultrametric trees or, consequently, divergence times. However, CASTLES, which is integrated into ASTRAL, can estimate branch lengths for internal and terminal branches in expected number of mutations. In the CASTLES literature, these are referred to as “substitution” units, although they do not assume the substitutions are equivalent to actual allele fixation events. This allows for the possibility of different substitution rates on different branches of the tree, which is important for analyses involving distantly related species. However, the simulations presented here assumed a strict clock, so the true gene trees in units of expected number of mutations are ultrametric. To compare with the branch length estimates of ASTRAL, the divergence time results for BPP and PICL were converted to branch lengths. Note that since BPP and PICL produce ultrametric trees, a bias in one branch must produce a bias opposite in sign in another branch and some branches must be equal in length. This does not apply to ASTRAL.

With BPP, terminal branch lengths tended to have low bias, except in the case of branch A and B with 8 samples and a piecewise-larger demographic model (Fig. S13-17). With 160 loci and *θ* = 0.0025, branches A and B were biased to be *∼*16% too short on average. It was only *∼*6% too short on average with *θ* = 0.01. There was also an opposing bias in branch AB for the same case. The length of ABC was biased by the demographic models for the unbalanced tree (Fig. S19). In the worst case, the piecewise-larger demographic model caused the branch length to be underestimated by *∼*15% with 160 loci, 8 samples, and the larger *θ*. There was a corresponding bias in the branch length of ABCD (Fig. S20). This corresponds to a much smaller bias in divergence time estimation of ABCD, where the time was *∼*3% too small. There was very little bias in the estimates of ABC on the balanced tree (Fig. S19). The demographic models introduced some bias to the branch length estimates of DE on the balanced tree, but the bias decreased with additional samples (Fig. S20).

PICL had little bias for the branch lengths of A, B, and C (Fig. S13-S15). Branch D had a positive bias for the smaller demographic models and a negative bias for the larger demographic models on the unbalanced tree with *θ* = 0.01 (Fig. S16). This directly corresponds to the bias observed in Fig. 5 and 6. On the balanced tree, the demographic models biased branch E up to *∼*7%, with the smaller demographic models causing the length to be underestimated and the larger models causing overestimation (Fig. S17). The demographic models led to substantial bias in the estimates of ABC and ABCD in the unbalanced tree and DE in the balanced tree (Fig. S19 and S20). In the worst case, the bias was associated with greater than 25% overestimation and 30% underestimation errors for branch ABC and ABCD, respectively, both for the piecewise-larger demographic model. As with bpp, this corresponds to a much smaller percent bias in the divergence time estimation. For the piecewise-larger model on the unbalanced tree, the divergence time of ABCD was *∼*7% too large on average.

With CASTLES through ASTRAL, the lengths of branches leading to extant taxa tended to be accurately estimated independent of the demographic model and other simulations conditions (e.g. topology, *θ*, and numbers of samples and loci) (Fig. S6-S10, S13-S17). The exception was branch E on the unbalanced tree which was positively biased with a high variance, particularly with the larger *θ* (Fig. S10 and S17). The bias was larger for the smaller demographic models. In the worst case, branch E was *∼*16% too large with the piecewise-smaller demographic model with 8 samples and 160 loci. However, the variance of the point estimates of the length of the branch ancestral to E was larger for the smaller demographic model in some cases (Fig. S10). The variance in branch lengths was also typically higher than PICL and BPP. The number on samples did not have a major impact on the inferences of terminal branch lengths.

In addition, many of the internal branch lengths were biased to be too small (branches AB and ABC on the balanced tree and branches ABC and ABCD on the unbalanced tree) with ASTRAL (Fig. 8, S11-S12, and S18-S19). This bias was more visually apparent when *θ* = 0.0025, but was present for *θ* = 0.01 as well. For example, the branch length of AB was *∼*43% too small across simulation conditions on the balanced tree with *θ* = 0.0025. The magnitude of the bias was similar for *θ* = 0.01, but the true branch length was 4 times larger. Branch length estimates of ABC were biased to be too small in all cases except the piecewise-larger demographic model in the unbalanced tree with *θ* = 0.01 (Fig. 8). Note that branch ABC did not have a parent branch that was impacted by non-constant demography for the balanced tree, while the parent of ABC was impacted by a non-constant demography for the unbalanced tree. Additionally, the length of DE was positively biased with the smaller demographic models with the larger *θ* (Fig. S12 and S20). The length of ABCD was typically biased to be too small, but in a few cases had close to zero bias (Fig. S12 and S20).

**Figure 8.**
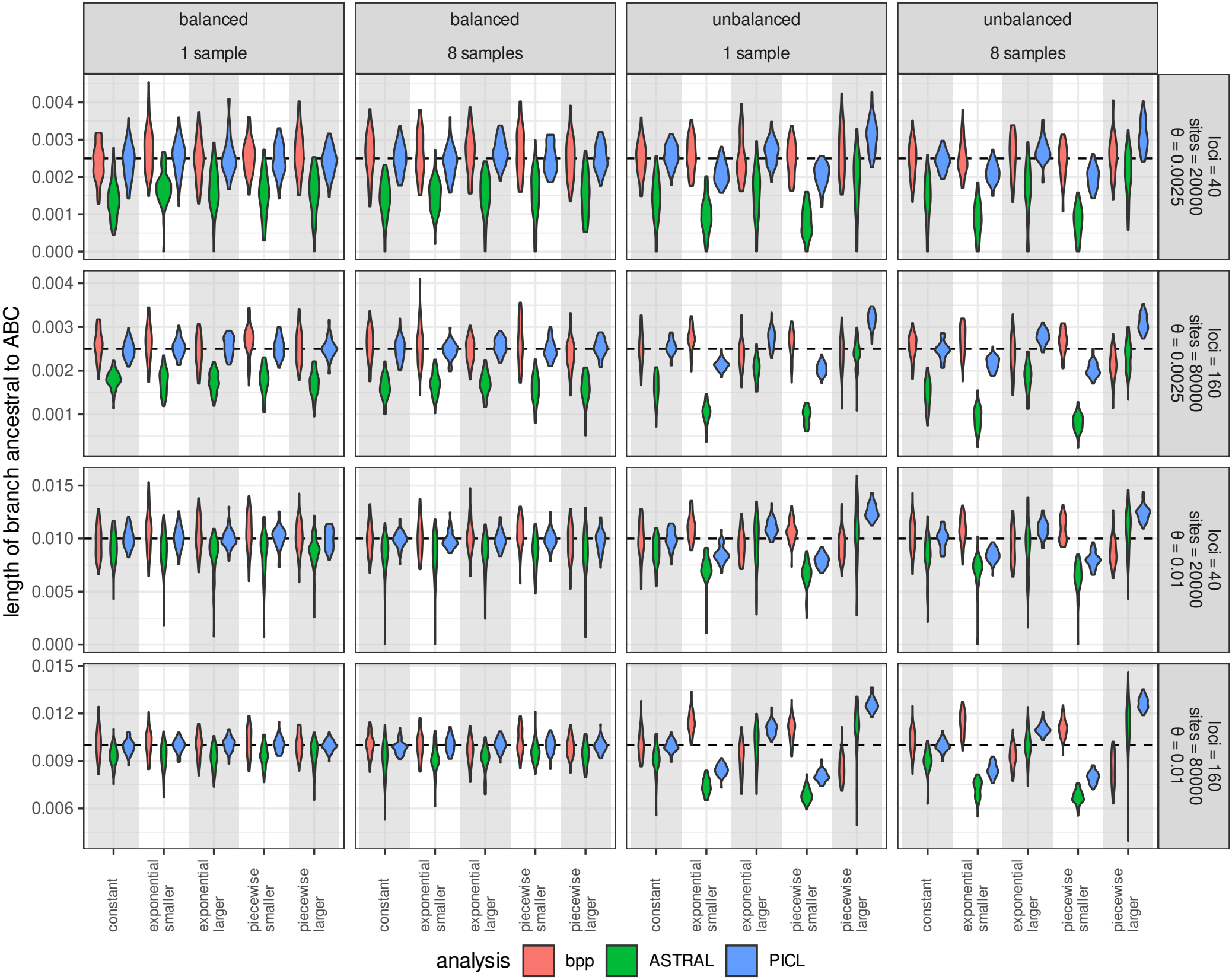
Branch length estimates of ABC. The columns show the tree topology and the number of samples. The rows show the number of loci, the number of sites, and *θ*. The number of loci does not apply to the PICL as all sites are independent conditional on the species tree. The colors show the inference method. Within each panel, the 5 demographic models are shown on the x-axis. The y-axis shows the branch length of ABC in expect number of mutations. Each violin plot is made the estimates across 50 replicate simulations, with the exception of BPP, where a small number of replicates have been removed due to lack of convergence. The dashed lines show the true branch lengths in expected number of mutations. The violin plots within the same gray or white vertical bar are for the same demographic model. The same datasets were used for the ASTRAL and BPP analyses.

### Effective population size estimates

Only BPP explicitly estimates the mutation-scaled effective population sizes, *θ*. One *θ* is estimated for each branch in the species tree. Estimates of *θ* tended to be close to the true values on the branches with a constant population size (Fig. S21 and S22). The variance of the point estimates decreased as the number of loci increased. For the balanced tree, the estimates of *θ* for population DE were impacted by the demographic model, with lower estimates for the smaller models and higher estimates with for the larger models (Fig. S21a). On the unbalanced tree, *θ* of population ABCD was impacted by the demographic model in a similar fashion, with lower estimates for the smaller models and higher estimates for the larger models (Fig. S21b). With multiple samples per species, the piecewise-larger demographic model had the largest impact on the estimates of *θ* for population A, where *θ* was estimated to be larger. In some cases, particularly with more loci and the piecewise-smaller scenario, the demographic model instead decreased estimates of *θ* for population A. The tree topology had a minimal impact on the estimated values of *θ* for tip populations. Lastly, *θ* for AB was biased to be large in the largest datasets (160 loci, 8 samples) with the smaller *θ* for both tree topologies.

## Discussion

Population sizes may vary widely over time within species. Even though many existing MSC-based methods allow population sizes to vary among species, they generally assume time-constant population sizes within species. The goal of this study was to investigate the impact of variable population size through time on species trees topology and divergence time inference. We examined the effect of exponential growth and piecewise constant demographic models with a variety of inference software through a simulation study. The impact of variable population size varied substantially by inference method, likely due to the fact each method utilizes different aspects of the data.

The fact that species’ population sizes vary through time is a serious violation of the assumptions of the models in MSC inference methods, since population size determines the rate of the Kingman coalescent. Theoretically, the probability of ILS depends on the ratio of the branch lengths and population size. This means changing the population size and/or the duration of time between population-divergence events can effectively make the inference problem easier or harder; if there is no ILS it is not very difficult to infer the correct tree topology. Demographic models with population size decreases should reduce the probability of ILS while larger population simulations should increase the probability of ILS. MSC based inference methods that infer population size are parameterized in terms of *θ*, the mutation-scaled effective population size, rather than the population size, since only the product of the mutation rate and population size is identifiable. In our simulations, two values of *θ* were used for the branches with constant population size and the branch lengths were scaled by *θ*. Due to this scaling, the distribution of RF distance between the gene trees and the species tree was very similar independent of the value of *θ*, but did depend on the demographic model.

However, the inference results varied depending on *θ*, even though the gene tree distributions were very similar and two values of *θ* were only differed by a factor of 4. Topologies were generally more accurately inferred with larger *θ* values across methods. A larger *θ* led to longer branch lengths in expected number of mutations on the gene trees, due to the scaling of the divergences times by *θ*. This effectively made the datasets with higher *θ*s more informative. Since the divergence times were scaled by *θ* = 4*Nµ*, a larger *θ* could be biologically interpreted as using sequence data from a region of the genome with a higher mutation rate. This suggests that using faster evolving regions may improve species tree topology inference, independent of the violations of the assumption of a constant population size demographic model. However, faster evolving regions also saturate more quickly, which may be problematic for older clades.

There was not a clear best method for topology inference in our simulations either with constant population size throughout the tree or changing demography, although MP-EST performed worst. There were some conditions where each of the other three methods, BPP, ASTRAL, and PICL performed best. This could partially be due to the very small trees used in this study. Well-behaved methods should improve performance with additional data. However, ASTRAL and PICL often had worse performance with more samples while BPP either had better or similar performance with more samples. Other studies have found that BPP tends to have higher accuracy than ASTRAL for difficult inference problems (high levels of ILS) (Shi and Yang, 2018; Zhu and Höhna, 2025). PICL is relatively new and has not been compared as extensively. The smaller demographic models had more accurate inferences and the larger demographic models had less accurate inferences, matching with predictions that the amount of ILS should be a major determinate of the difficult of topology inference.

The impact of time-varying population size on divergence time and branch lengths depended on the inference method used. All coalescent based methods outperformed the concatenation-based method BASEML, which almost always overestimated divergence times. The point estimates from BPP were minimally impacted for the balanced tree and were slightly biased by the demographic models for the unbalanced tree. The coverage for the divergence times was too low with more informative datasets, especially for the unbalanced tree. This occurred on the internal nodes with non-constant demographic models and the parent node of the tip with a non-constant demographic model. Larger demographic models led to divergences time estimates that were too young while smaller demographic models led to estimates that were too old on the branches with the the non-constant population sizes. Since divergence time and *θ* are often negatively correlated (Rannala and Yang, 2003), an overestimated *θ* from the larger demographic models caused the divergence time to be too young while an underestimated *θ* from the smaller demographic models caused the divergence times to be too old. The bias for the smaller population models can be explained similarly.

PICL tended to overestimate divergence times with larger demographic models and underestimate it with smaller demographic models. Since PICL assumes a fixed *θ*, estimates of *θ* were too small for the larger demographic models. A truly larger *θ* leads to more genetic diversity between species on average, which PICL interprets as older divergence times. The bias with smaller population models can be explained similarly. While the simulations did not include branches in the tree with different, but constant, values of *θ*, the current requirement that the entire tree has a constant *θ* likely causes model violation and estimation bias for these cases as well. Future developments in PICL plan to relax this assumption, which may improve inferences with non-constant demographic models.

Independent of the demographic model or conditions, CASTLES in ASTRAL tended to accurately estimate terminal branch lengths, as measured in units of mutations (i.e. substitutions units in the terminology of the CASTLES literature). However, internal branch lengths were often underestimated, even under a constant demographic model. This is a known bias for the original CASTLES, but it has not been reported in the current version in ASTRAL (Tabatabaee et al., 2025; Zhang et al., 2025). Smaller or larger demographic models did not have a consistent impact on the bias across topologies and conditions. In some cases, the demographic models biased the branch lengths to be more positive constant demographic model, though always not enough to cancel the baseline negative bias. Since ASTRAL does not assume an ultrametric tree, a bias in one branch does not necessarily mean there will be a bias in a different branch. This assumption contrasts with BPP and PICL, which do assume ultrametric trees. To obtain divergence time estimates from an ASTRAL analyses, a secondary analysis must be run (Tabatabaee et al., 2026), and the performance of such a pipeline was not evaluated in this study.

While the piecewise-larger and exponential-larger models both had a portion of an affected branch with *θ* larger than the baseline value for the rest of the tree and a portion with the baseline value, they did not always have the same impact on inferences. Additionally, the exponential models had an order of magnitude larger change in population size than the piecewise models, but the exponential models sometimes had more accurate inferences. For instance, the coverage for *θ* was better for the exponential-larger than the piecewise-larger demographic model for BPP. This may be related to the times of the demographic change and how informative the data are about the *θ*. For piecewise constant models, the middle third of the branch had a different effective population size. For the exponential models, the population size started decreasing (backward in time) at the midpoint of the branch. The estimates of *θ* tended to be more extreme for the piecewise demographic models than the exponential models, even though the difference between the maximum and minimum values was smaller for the piecewise models. Intuitively, going backwards in time, changes in population size that are at the end of a very long branch are unlikely to leave signatures in the data, since most lineages will coalesce before the population size changes. Likewise, demographic change on very short branches may leave little signature as very few lineages will coalesce. This suggests that even if very large population size changes have occurred within a population, the specific history and timing may have a larger impact than the absolute magnitude of population size change.

The analyses using ghost populations in BPP to correctly specify a piecewise constant demographic models greatly improved the coverage probabilities of the divergence time estimates. While this suggests that it would be worth adding additional model complexity to existing models to achieve better statistical properties, there are still many technical challenges. In the ghost population analysis, the number of segments in the piecewise constant demographic model was fixed to the true value (three segments, which meant two ghost populations on a branch) and assigned to the correct branch. A piecewise constant model could be used as a generic model that could approximate many other demographic models. However, in practice the numbers of breakpoints is unknown and would need to be estimated. Allowing the model to infer the number of break points would likely require approaches such as reversible-jump MCMC to sample among candidate models with different numbers of estimated parameters (Green, 2003). Even if the branches with variable population size and type of demographic model (piecewise constant) is treated as known, as we did, allowing too many breakpoints without autocorrelation may lead to noisy estimates, overfitting, and rapid and unrealistic changes in population size (e.g. Pybus et al., 2000). Moreover, the MCMCs mixed very poorly in some cases, likely due to a limited amount of information in the data about the time of the older population size change within population A. Different priors or different kinds of joint proposals on the breakpoints (e.g. the divergence times in our BPP-ghost model) and *θ*s may improve mixing, but mixing will likely remain an issue. Additionally, much larger datasets may be needed to infer more complex demographic histories, as the times of the population size changes and population sizes were often not estimated very precisely and accurately, respectively (results not shown). The improvements in coverage may be partially due to the additional variance in parameter estimates rather than a reduction in bias alone.

Variable population sizes impacted the point estimates of divergence times and topology inferences for different methods in some, but not all, cases. While estimates were inaccurate for some of the demographic models, is that a sufficient reason to develop complex new models and inference machinery? There are two major reasons to develop more complex models: (1) for more desirable statistical properties such as lower bias and better coverage under such models and (2) explicitly modeling time variable population sizes may allow us to learn more about population histories. The ghost population analyses suggest that in at least some cases, there is information in the data to infer more complex demographic histories, such as in the extant species, though mixing remains a large issue (results not shown). Many practicing phylogeneticists see population size as a nuisance parameter. However, inferring population size change through time may reveal patterns that may be difficult to investigate with other methods, such as bottlenecks around the time of speciation that could be associated with the mode of speciation (Knowles and Maddison, 2002).

Non-constant population size is just one of many model violations that are likely common in MSC datasets. Another assumption of concern is ignoring population structure within species. Population structure can lead to inferences of changing effective population size through time, even when the population sizes are constant (Wakeley, 1999; Heller et al., 2013). In a simple case with a N-island system, samples from within the same deme tend to coalesce quickly, known as the scattering phase (Wakeley, 1999). Then, samples must migrate before they can coalesce with sequences from other population, leading to longer coalescent waiting times, known as the collecting phase. This can lead to inferences of population bottlenecks forward in time (a population expansion going backwards in time) (Wakeley, 1999; Heller et al., 2013; Chikhi et al., 2010). Changes in population structure, such as changing connectivity and migration rates between populations, may also lead to inferences of changing population size over time (Mazet et al., 2016). Since population structure and demographic changes can be confounded, population structure may cause similar impacts on species tree and divergence time inference as demographic changes within a species. Moreover, if inference methods are developed to infer variable population size within populations with the MSC, additional work will be needed to investigate whether signatures of demographic changes can be distinguished from population structure.

From a practical standpoint, our study suggests that the current approaches for topology inference are reasonably robust to model demographic misspecification. Although our study did not include large trees, BPP may perform best for trees that are sufficiently small in the face of non-constant demography, while ASTRAL performs reasonably well for larger trees. However, additional samples can worsen the accuracy topology estimation with ASTRAL, while such accuracy tends to improve inferences with BPP. The user-specified value of *θ* the current version of PICL applies to all branches in the species tree may reduce how accurately it infers topology, where future developments will likely relax this model assumption and improve accuracy.

For divergence time and branch length inferences, PICL and ASTRAL were more negatively impacted by non-constant demographic models, and analyses with BPP should be preferred when computationally tractable. In particular, ASTRAL seems to have a persistent negative bias in many cases, which led to a larger percent error on short branches. That said, ASTRAL and PICL are very fast and may be some of the only options for larger trees. For PICL and BPP, the demographic models tend to cause biases in opposite directions. This could suggest the specific kinds of demographic model violations, especially if one has an *a priori* hypothesis of a particular kind of demographic event on a branch, such as a bottleneck, although this may be sensitive to PICL’s assumption of a single *θ* for the entire tree. Time-variable population sizes had a larger impact on branch length estimation than divergence time estimation in term of percent error. This suggests that analyses that depend on branch lengths, such as analyses associating rates of molecular and phenotypic evolution, may be more severely impacted than questions the depend only on absolute time, such as whether a species originated before or after a particular geologic event.

## Methods

### Simulations

Multispecies coalescent simulations were conducted under a broad range of conditions to investigate the impact of demographic change within a species on species tree inference, including both topology and divergence time. Gene trees were simulated using MSPRIME version 1.4.0 (Baumdicker et al., 2022) on a balanced and unbalanced five tip tree topology with an additional outgroup species (Fig. 1) using five different demographic models, constant population size, exponential growth with larger and smaller population size, and a piecewise constant with larger and smaller population size (Fig. 2, see below). The tree topologies and branch lengths were chosen to match previous studies (Zhu et al., 2022; Ji et al., 2025). Similar to previous studies, different divergence times were used for simulations focused on inferring topology versus branch lengths (Fig. 1) (Zhu et al., 2022; Ji et al., 2025). The branch lengths for topology inference were short enough to induce a substantial amount of ILS, which should make the inference problem challenging. The divergence time inference datasets had longer internal branches, but still had differences between the gene trees and species trees in both topology and branch lengths (see *Gene tree distributions*, Fig. 3). For the constant population size simulations, *θ*, the mutation-scaled effective population size, was 0.01 or 0.0025 in all branches, matching previous studies. This could be thought of using regions of the genome that have different mutation rates, which would result in different divergence times in expected number of mutations but the same absolute divergence times. A per generation mutation rate of 10^−8^ was assumed to convert to generations for MSPRIME.

For the simulations with exponential growth and piecewise constant population size, one branch terminal and one internal branch had time varying population sizes. In the unbalanced tree, this was the branch leading to species A and the branch connecting the MRCA of all ingroup taxa and the MRCA of A, B, C, and D (Fig. 1). In the balanced tree, this was the branch leading to species A and the branch connecting the MRCA of D and E to the MRCA of all ingroup species. In all other branches the population sizes were constant (i.e. *θ* = 0.01 or 0.0025). The effect of both an increase or decrease in population size in comparison to the rest of the tree was investigated. In the exponential growth simulations, the population started (forward time) as 0.01*N* , growing to *N* by the midpoint of the branch, where *N* is the effective population size on the branches of constant size (Fig. 2b). Alternatively, the population size started (forward time) as *N* and grew to 100*N* by the midpoint of the branch (Fig. 2c). In the piecewise constant simulations, the population size started and ended equal to *N* , but was either 0.1*N* or 10*N* for the middle third of the branch (Fig. 2d and e, respectively).

Simulations were conducted with 1 and 8 samples per species. Separate datasets were used for methods designed for with linked (gene tree based) and unlinked sites (site based). For gene tree based methods, the simulated data had 40 and 160 loci per dataset with 500 base pairs per locus. For PICL, the simulated data had 20,000 or 80,000 independent sites, matching the total number of sites in the 40 and 160 loci datasets, respectively. Sequence data was simulated using SEQ-GEN (version 1.3.5) assuming a per generation mutation rate of 10^−8^ per site (Rambaut and Grass, 1997). Sequence data was simulated with a JC model (Jukes and Cantor, 1969). Each set of simulation conditions had 50 replicates. A total of 5 demographic models*×* 2 topologies*×*2 thetas*×*2 sample sizes*×*2 loci*×*50 replicates*×* 2 data types = 8, 000 datasets were generated for topology inferences and an additional 8,000 datasets were generated for divergence time inference. Note that only half of those datasets were analyzed with any one method, as the unlinked data was only analyzed with methods that assume unlinked sites and the linked data was only analyzed with methods that assume linked sites within a locus.

### Gene tree distributions

Effective population size impacts gene tree distributions. Depending on the branch lengths in the species tree, the distribution of topologies of the gene trees may or may not vary substantially based on the population demographic model. For example, a species tree with a bottleneck on a long internal branch close to the parent node may be nearly indistinguishable in topological distribution from a case with constant population size. This is because a long branch provides ample time for all lineages to coalesce prior to the bottleneck (backwards in time). If the gene tree distributions are similar, then the inference methods should behave similarly, independent of the demographic model. To assess whether the gene tree distributions were different for the demographic scenarios, the Robinson-Foulds (RF) distance from the species tree was computed for gene trees with one sample per species using the R package phangorn (Schliep, 2011). Replicates for each set of conditions (*θ*, topology) and different number of loci (40 vs 160) were combined to summarize the distributions of RF values. Only the datasets with linked sites were included. Since the divergence times are scaled by *θ*, the gene tree distributions should be the same, independent of *θ*. Even so, inferences may differ since the branch length in expected number of mutations may impact how difficult it is to infer the correct gene tree topology. Gene tree distributions separated by *θ* and topology are shown in the supplement (Fig. S2 and S3).

### Species tree inference

Species tree inference was performed using several programs under conditions that should favor optimal performance in all methods, apart from performance specifically related to the model violation conditions this study assessed. The analyses include full Bayesian inference (BPP), two-step methods (ASTRAL and MP-EST), and site-based methods (PICL).

For all linked datasets, species tree inference was performed with BPP version v4.8.7 using a JC model (Flouri et al., 2018). The outgroup was not included in the analyses. All rooted species tree topologies were equally probable in the prior. The initial tree was the true species tree. The starting tree impacts the rate of convergence but not the posterior probabilities of the tree topologies (e.g. Ji et al., 2025). The *θ* prior was Γ(2, 800) and the *τ* prior (for the root) was Γ(2.5, 200) for the simulations with *θ* = 0.0025. The *θ* prior was Γ(2, 200) and the *τ* prior (for the root) was Γ(5, 100) for the simulations with *θ* = 0.01. BPP was run with a burnin of 20,000 iterations with 50,000 samples, sampling every fourth iteration. Two replicate MCMCs were run for each dataset. Convergence was assessed with the R package rwty using the approximate effective sample size (ESS) (Warren et al., 2017). If the approximate ESS value of either chain was less than 200, the chain was considered to have failed to converge. All MCMCs has approximate ESS values above 200 or NA. The MCMCs with the lower ESS values (but above 200) or NAs had the correct tree inferred with near or equal to 1.0 posterior probability. Additionally if the maximum *a posteriori* (MAP) tree (the tree topology with the highest marginal posterior probability) differed between the two runs, the MCMCs were considered to not have converged. This resulted in removing 114 datasets of 4,000 from all further analyses. The MAP tree was used at the point estimate for the summaries for the BPP results. Coverage for tree topology was calculated across simulation conditions. The coverage for topology is the proportion of replicates where the true tree is in the 95% credible set. It is unlikely that the probability of the any *n* most probable trees will sum exactly to 0.95. This was accounted for by correcting for the probability over 0.95, similar to Huelsenbeck and Rannala (2004).

For all linked datasets, maximum likelihood trees were inferred with RAxML-NG version 2.0.1 with a JC model with 10 parsimony and 10 random starting trees (Kozlov et al., 2019). ASTRAL-IV version v1.25.4.8 was run with species O as the outgroup using the default settings using the RAxML-NG trees as input (Zhang et al., 2025). MP-EST version 3.0 was run using 10 runs per dataset using the RAxML-NG trees as input (Liu et al., 2010).

For all unlinked datasets, PICL version 1.2 (commit 5195c80) was run with the constant population size model. *θ* was set to the true value of *θ* from the branches with constant population size. Note, this version of PICL assumes the entire tree has the same *θ*. Using the true value of *θ* should favor the program performance, as empirically the true value will never be known and would have to be estimated *a priori*. The outgroup was removed from the alignment prior to analysis. Settings included a maximum of 300,000 iterations in the tree search, 3 iterations for tree scaling, opt_slope was -0.01, prob_bound was 0.05, and *β* was 0.005. The rate_param was set to 1. The search was performed from a random starting tree. The tree search used simulated annealing for the nearest neighbor interchange proposals. Four tree searches were performed for each dataset by running the program 4 times independently with different seeds. The tree with the largest likelihood was taken as the maximum likelihood tree.

To evaluate the impact of using an unknown *θ* on PICL, *θ* was first estimated for the eight sample datasets, and then the estimated *θ* was using as the fixed *θ* for inference. The data was prepare using a custom python script to create a vcf file for each dataset and BCFTOOLS version 1.13 to subset the dataset for each species (Danecek et al., 2021). *θ* was estimated using VCFTOOLS version 0.1.18 with `--window-pi` independently for each of the five non-outgroup species (Danecek et al., 2011). The estimates for the five species were averaged to obtain a estimate of *θ* to use for PICL. Then, PICL species tree inference was re-run with the same settings and number of replicates as previously used, except for the input value of *θ*. This was done only for the datasets with eight samples per species, as *θ* cannot be estimated for contemporary species with a single sample per species.

### Summarization

The RF distance was used to compare the inferred species tree topologies to the true species tree topology for all methods (Robinson and Foulds, 1981). The outgroup was added to the inferred trees from the PICL and BPP analyses to compare to the other methods. Note that RF distance uses unrooted trees, so if there were no outgroup, multiple rooted topologies would have the same RF distance. If species tree topology inference is relatively insensitive to model misspecification in the effective population size, then the RF distance should be similar across simulations with different demographic models.

### Divergence time inference

A subset of programs were used to infer divergences times since some of the programs used to infer topology infer do not infer ultrametric trees (e.g. ASTRAL) or only infer branch lengths in coalescent units (e.g. MP-EST) rather than expected number of mutations. In addition, unsampled “ghost” populations were used to correctly specify the piecewise constant demographic models using in BPP, and the non-coalescent divergence time inference program BASEML was used to infer divergences times for comparison.

Divergence time inference was performed with BPP using the true tree topology and a JC model. The outgroup was not included in the analyses. The *θ* priors and root age priors matched the priors used in topology estimation analyses. BPP was run with a burnin of 5,000 iterations with 50,000 samples, sampling every 4 iterations. Two MCMCs were run for each dataset. Convergence was assessed by checking that all ESS values of the species tree parameters and the log likelihood as reported by BPP were above 200 for both MCMCs. The convergence of the two MCMCs to the same distribution was assessed by using the Gelman diagnostic in the R package coda (Gelman and Rubin, 1992; Plummer et al., 2006). If the Gelman diagnostic was above 1.1, the MCMCs were considered not converged. The Gelman diagnostic was above 1.1 for a single pair of MCMCs. MCMCs with the ESS values below 200 as reported by BPP were also considered potentially not converged. Sixty-seven MCMCs had ESS values below 200. For the MCMCs with low ESS values, the posterior distributions from the two MCMCs were compared in tracer (Rambaut et al., 2018). The pairs tended to have very similar distributions, and usually one of the MCMCs had a period of poor mixing for one of the *θ*s. As such, if only one of the two MCMCs for a dataset had any ESS values below 200, the other MCMC was used in analysis summaries. If both of them had low ESS values, the dataset was removed from the analysis summaries. This resulted in removing 4 of 4,000 datasets in addition to the one removed following the Gelman diagnostic criteria. For analysis summaries, the mean of the posterior distribution was used as the point estimate for the divergence times.

Although BPP does not have any models with changing population size within a branch directly implemented, it is possible to use a piecewise constant population model with a fixed number of breakpoints on a branch where the times of the breakpoints are inferred, allowing the population model to be correctly specified for the piecewise constant simulations. This was accomplished by adding additional species without samples to the tree to split the branch into separate ancestral species (Fig. S1). These analyses are referred to as “ghost”, since the analyses were set up with populations without samples, often referred to as ghost populations. However, in this set up, those were not simulated but unsampled populations; they were populations introduced to solely to correctly specify the demographic model given the assumptions of BPP. In contrast, ghost populations often refer to real, unsampled populations. For the datasets with a single sample from each species, two additional species were added to split the internal branch with a piecewise constant population size into three pieces (internal branches). Since BPP assumes a constant population size for each population, this results in a piecewise constant model along branch DE in the balanced tree and ABCD in the unbalanced tree (Fig. 1c,d, and S1 a,c). Note that the population size of species A cannot be inferred with a single sample from A. For the datasets with eight samples per species, four additional species were added to split both branches with piecewise constant population sizes into three pieces (Fig. S1 b,d). The rest of the BPP settings remained the same as the previous analyses. BPP was only run under these settings for datasets simulated with piecewise constant population sizes. When convergence was assessed in the same manner as the previous divergence time analyses in BPP, many MCMCs did not converge, especially in cases with eight samples per species. For some of the simulation conditions, zero of the hundred MCMC achieved ESS values above 200 for all parameters. In particular, the divergence times and *θ*s associated with the ghost populations which split population A mixed very poorly with strong correlations between the divergences times and *θ*. All other parameters tended to mix significantly better. Rather than report no results, all results were included. However, MCMC mixing was a serious issue and results should be interpreted with caution. As with the other BPP analyses, the mean of the posterior distribution of the divergence times was used as the point estimate the results summaries.

PICL was run with the constant population size model to estimate branch lengths with the true tree topology. A single analysis was run for each dataset. All other settings matched the settings used for the analyses on species tree inference. Similar to the topology estimation, divergence times were also estimated with PICL by first estimating the *θ* and then using the estimated *θ* as the fixed value of *θ* for inference. *θ* was estimated in the same way as was described for topology inference. As before, this analysis was only run for datasets with eight samples per species.

Divergence times were estimated with BASEML in PAML (version 4.10.10) for all linked datasets with one sequence per population (Yang, 2007). The sequences at each locus were concatenated. A JC model without rate variation was used assuming a strict clock. BASEML is a maximum likelihood program that does not use a MSC model, and thus it may be expected to overestimate divergence times.

### Coverage

The coverage probability, the probability that the true simulation value was in the 95% credible interval was assessed for BPP using the 95% highest posterior density intervals reported by BPP. Without model misspecification, the true value should be within the credible intervals 95% of the time when simulating from the prior. Even though the species tree parameters were not simulated from the priors, the coverage should still be close to 0.95. If divergence time estimation is relatively insensitive to misspecification of the effective population sizes, then the results (point estimate, coverage) should be similar when the model is correctly specified (constant population size simulations) and when the model is misspecified (piecewise constant and exponential growth simulations).

### Branch length inference

CASTLES, which is integrated in ASTRAL-IV, was used to estimate branch lengths in expected number of mutations (Tabatabaee et al., 2023; Zhang et al., 2025). Note that (Tabatabaee et al., 2023) refers to this as substitution units, although they do not assume the that substitutions are fixed differences. Similar to the topology inference analyses, maximum likelihood trees were inferred with RAxML-NG with a JC model with 10 and 10 parsimony random starting trees to use as input for ASTRAL. The method does not produce ultrametric trees, so the branch lengths were compared with the inferences from BPP and PICL rather than the divergence times. Note, these same BPP and PICL analyses were used for the divergence time and branch length results.

### Effective population size inference

BPP infers mutation-scaled effective population size (*θ*) as part of divergence time inference. The inferred population sizes were summarized by the mean of the posterior distribution and compared across demographic models and simulation conditions. The other programs used to infer divergence times and branch lengths do not estimate effective population size.

## AI statement

The free version ChatGPT was used to write bash scripts to process the output files of BPP and PICL. The scripts themselves and output of the scripts were checked by hand for several examples. AI was not used to write other scripts or to write any of the manuscript text.

## Software and Code Availability

Analysis scripts are available at https://github.com/nage0178/Ne_MSC.

## Author contributions statement

A.A.N. and M.J.L conceived the experiments, A.A.N. conducted the experiments, A.A.N. and M.J.L analyzed the results, A.A.N. wrote the initial manuscript draft, and A.A.N and M.J.L edited and reviewed the manuscript.

## Acknowledgments

We would like to thank the Landis lab members (Albert Soewongsono, Ammon Thompson, Sean McHugh, and Raymond Castillo) for helpful feedback concerning this project and Laura Kubatko her generous assistance running PICL. We would also like to thank Tomáš Flouri, Dhruv Arora, Yasamin Tabatabaee, Chao Zhang, and Adam Leaché for answering questions related to inference software.

