## supplemental information for "Impact of Variable Population Size on Species Tree and Divergence Time Inference"

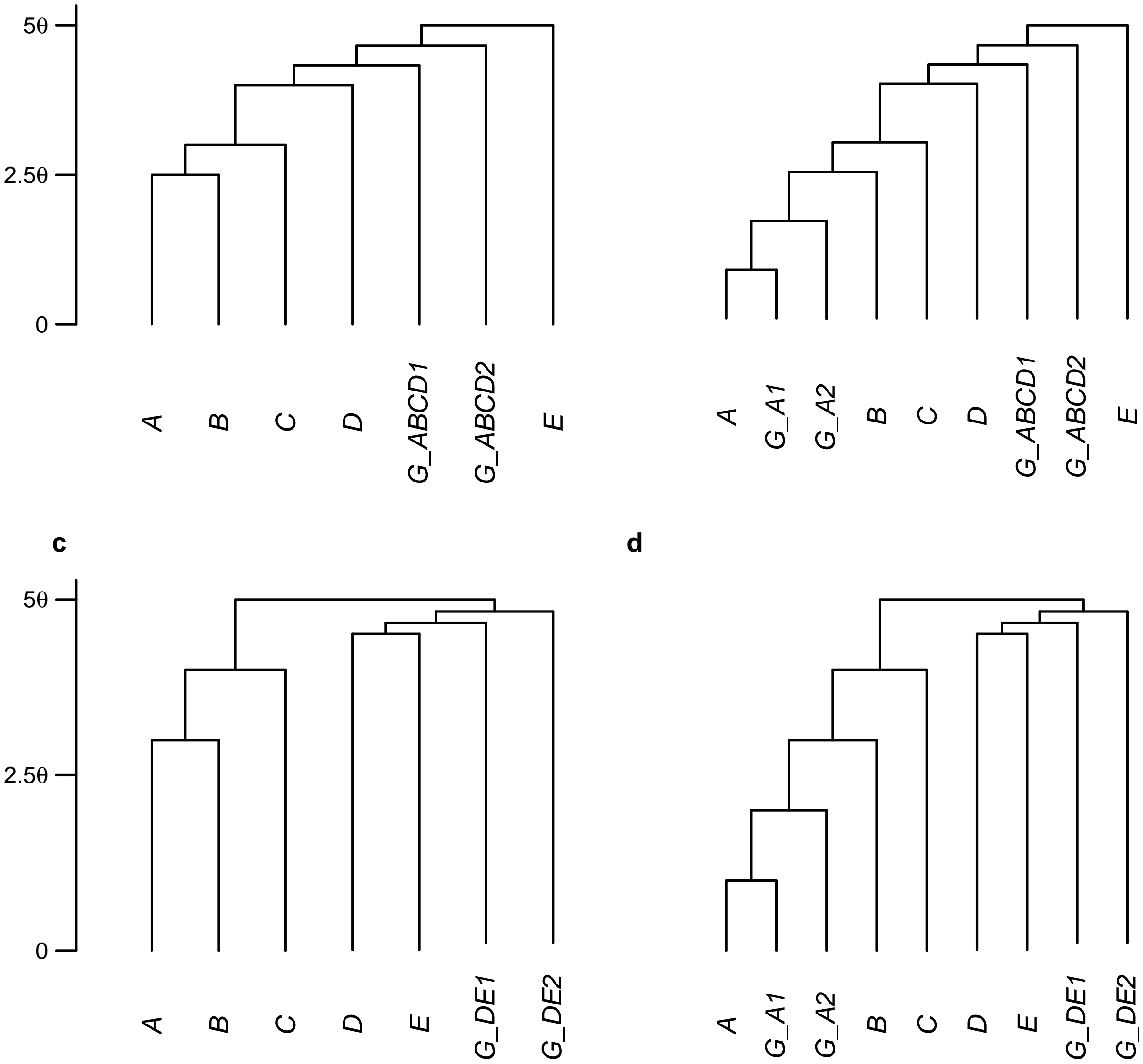



Figure S1: Tree used for the piecewise constant demographic model in BPP using ghost populations. Trees (a) and (b) show the unbalanced tree and (c) and (d) are the balanced tree. (a) and (c) show the trees for analyses with a single sample per species. (b) and (d) show the trees for analyses with eight samples per species. The tips with “G_” labels are the ghost populations, which have no sequence data. The additional ghost species split the populations with a piecewise constant population demographic into three populations each. During inference, each of the populations has its own $\theta$. With a single sample in population A, the $\theta$ for A cannot be estimated. This is due to the fact there cannot be any coalescent events within A. Thus, there is no reason to include ghost populations to split population A into time epochs with different population sizes with a single sample.

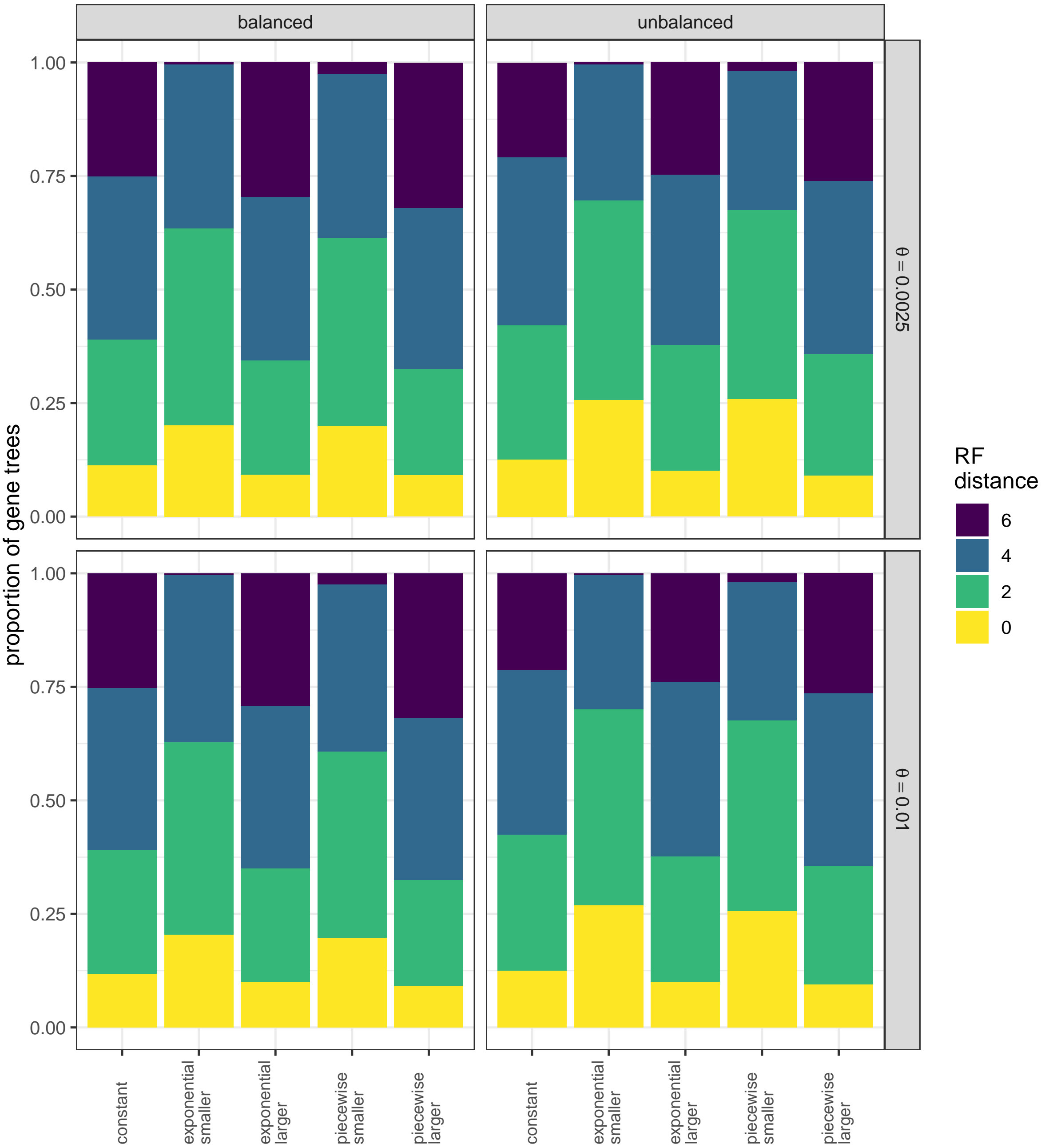


Figure S2: Distribution of Robinson-Foulds (RF) distances for gene trees in the topology simulations. The columns show the tree topology and the rows show $\theta$ for the branches with constant population size. The RF distance was measured between the simulated gene trees and a tree matching the species tree topology. Only the simulations with a single sample per species were included. Since the divergence times were scaled by $\theta$, the top and bottom panels are expected to be very similar. The outgroup was included when calculating RF distances.

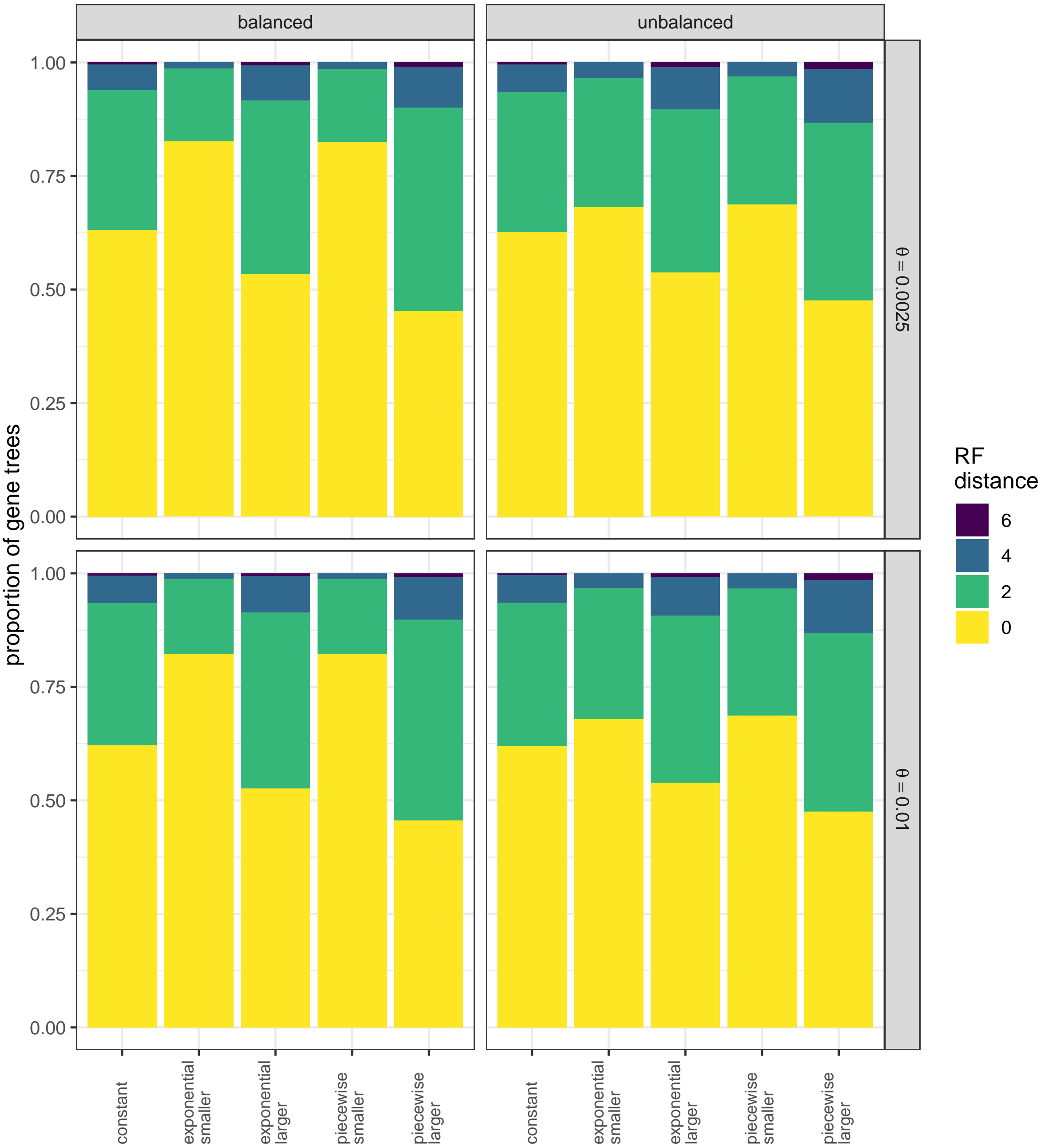


Figure S3: Distribution of Robinson-Foulds (RF) distances for gene trees in the divergence time simulations. The columns show the tree topology and the rows show $\theta$ for the branches with constant population size. The RF distance was measured between the simulated gene trees and a tree matching the species tree topology. Only the simulations with a single sample per species were included. Since the divergence times were scaled by $\theta$, the top and bottom panels are expected to be very similar. The outgroup was included when calculating RF distances.

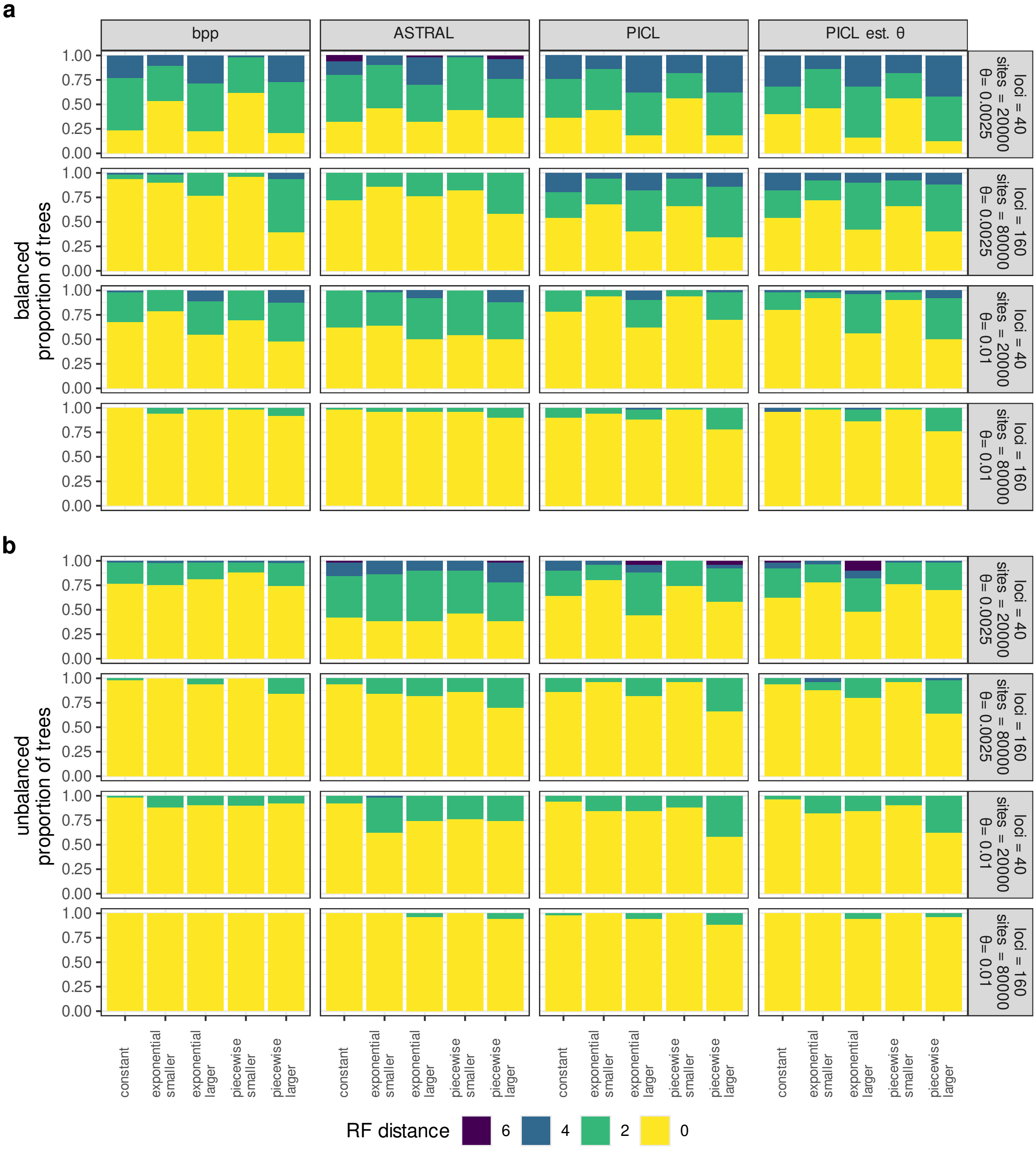


Figure S4: Distribution of RF distances between true and inferred trees for datasets with eight sample per species. Inference on the balanced and unbalanced tree topology are shown in panels left two and right two panels, respectively. Each column shows a species tree inference method. PICL est. $\theta$ refers to the analyses where $\theta$ was first estimated from the sequence data and treated as known, as opposed to using the true simulation value. Each row shows a combination of the number of loci, number of sites, and $\theta$. All sites were independent for both PICL methods, so the number of loci listed does not apply. Within a single box, the five distinct demographic scenarios are shown. Each stacked bar plot is comprised of 50 replicates, except it cases where a small number of datasets were removed due to lack of convergence for the BPP results only. The same datasets are used for the ASTRAL and BPP analyses.

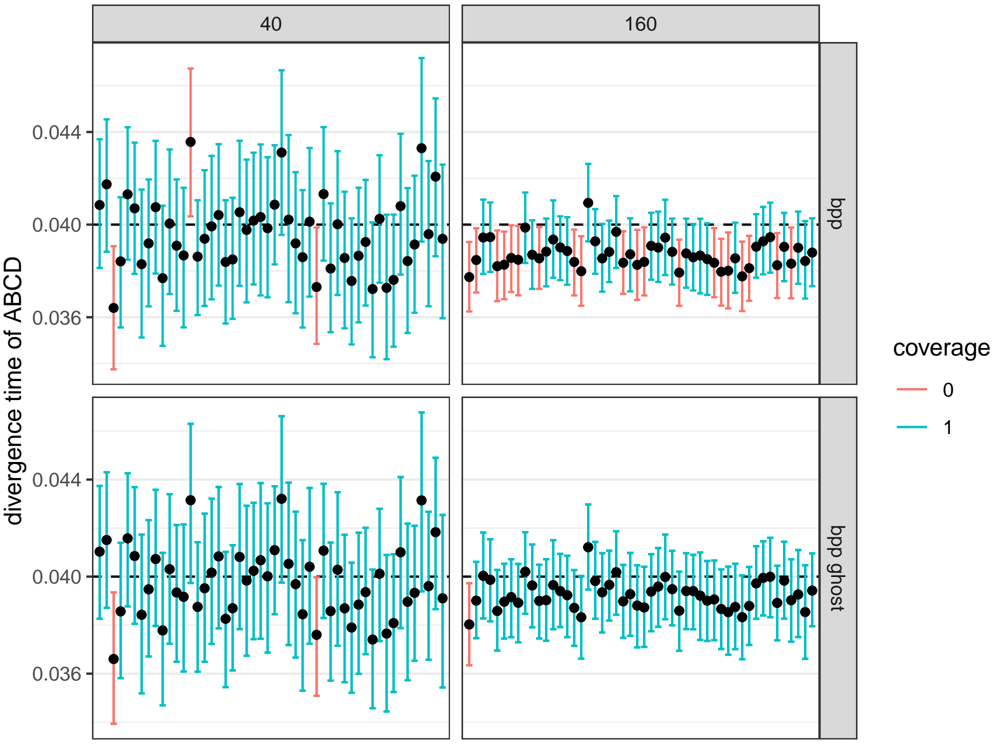


Figure S5: The point estimates and 95% credible intervals for the divergence time of ABCD on the unbalanced species tree. These datasets had a piecewise larger demographic model with $\theta = 0.01$ and one sample per species. The x-axis shows the replicate datasets. The y-axis shows the divergence time. The black dots show the mean of the posterior distribution for each replicate dataset. The colored bars show the 95% highest posterior density intervals colored by whether they contain the true value. The dashed line show the true value of the divergence time. The columns show the number of loci. The rows show the analysis. All analyses shown had the Gelman diagnostic below 1.1 and ESS values of above 200 for the species tree parameters and the log likelihood.

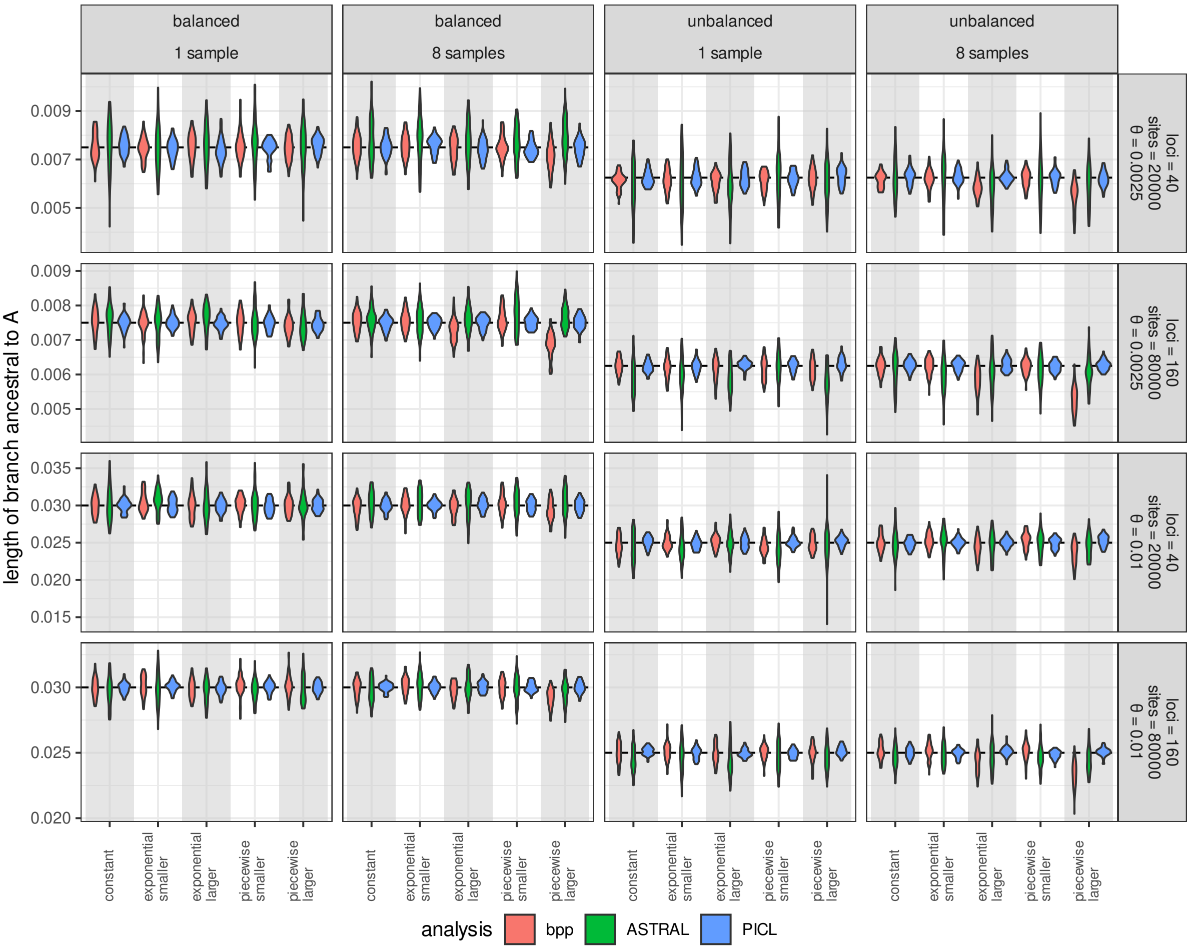


Figure S6: Estimates of the length of the branch ancestral to species A. The columns show the tree topology and the number of samples. The rows show the number of loci, number of sites, and $\theta$. The number of loci does not apply to PICL, as all sites were independent conditional on the species tree. Within each panel, the 5 demographic models are shown on the x-axis. Each violin plot is made the estimates across 50 replicate simulations, except for BPP where a small number of replicated were removed due to lack of convergence. The dashed lines show the true values in expected number of mutations. The colors show the inference method.

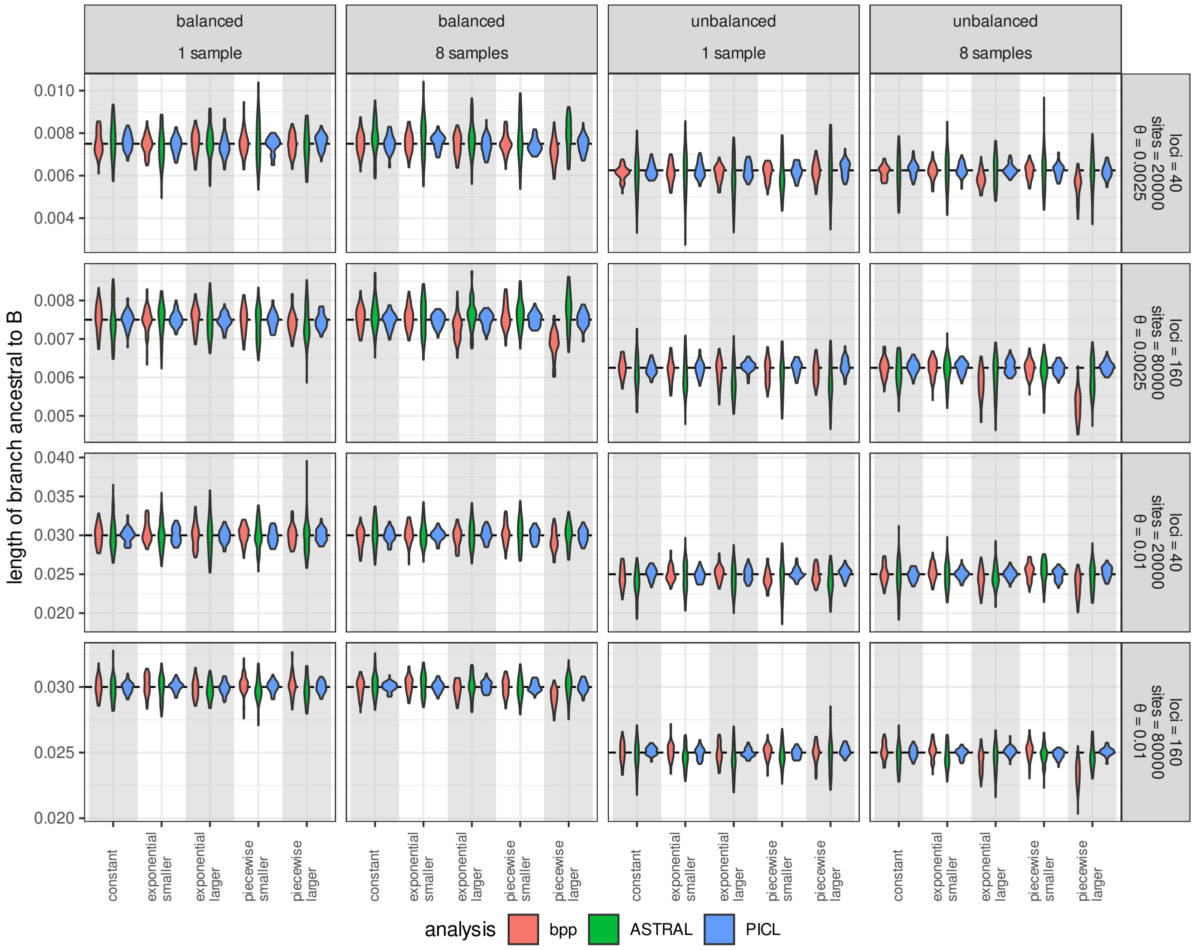


Figure S7: Estimates of the length of the branch ancestral to species B. The columns show the tree topology and the number of samples. The rows show the number of loci, number of sites, and $\theta$. The number of loci does not apply to PICL, as all sites were independent conditional on the species tree. Within each panel, the 5 demographic models are shown on the x-axis. Each violin plot is made the estimates across 50 replicate simulations, except for BPP where a small number of replicated were removed due to lack of convergence. The dashed lines show the true values in expected number of mutations. The colors show the inference method.

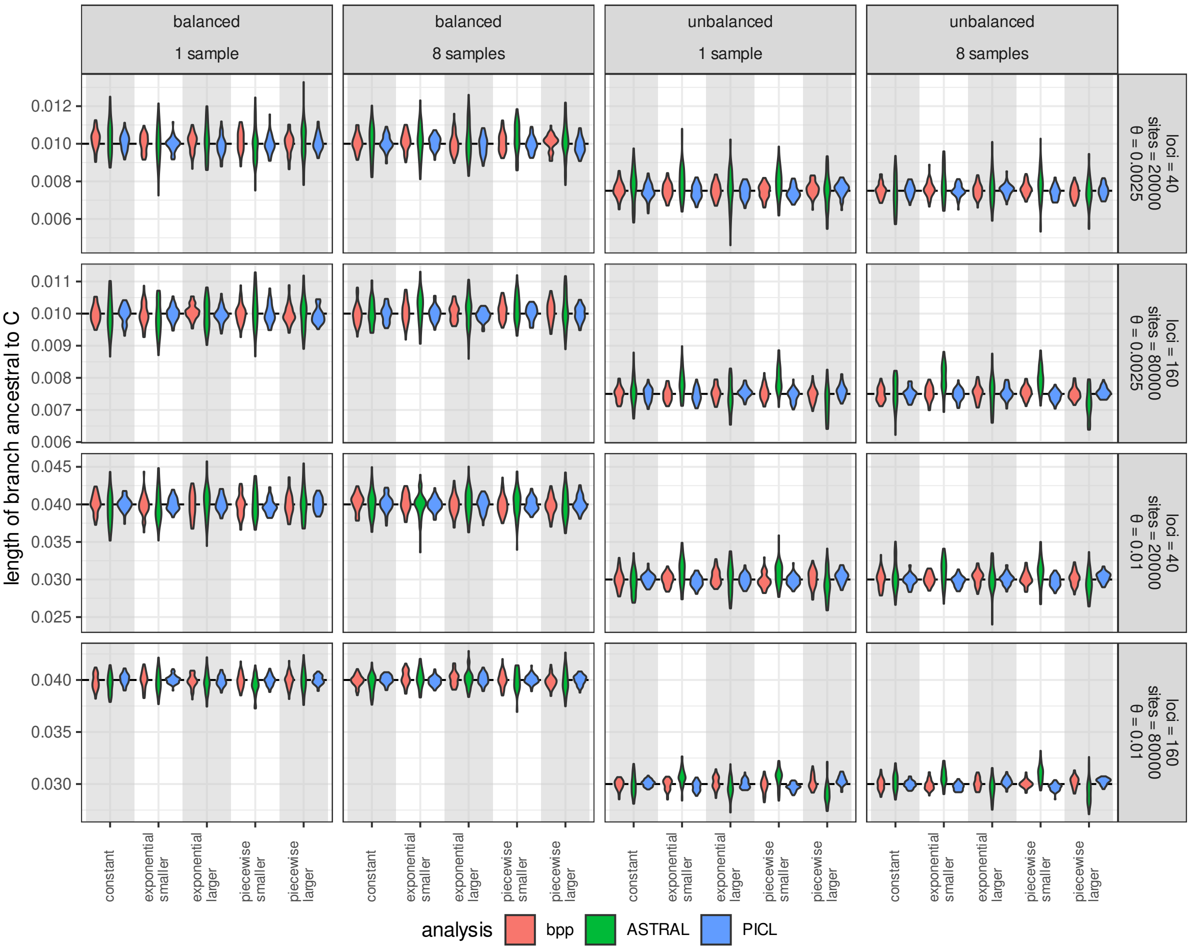



Figure S8: Estimates of the length of the branch ancestral to species C. The columns show the tree topology and the number of samples. The rows show the number of loci, number of sites, and $\theta$. The number of loci does not apply to PICL, as all sites were independent conditional on the species tree.The rows show the number of loci and $\theta$. Within each panel, the 5 demographic models are shown on the x-axis. Each violin plot is made the estimates across 50 replicate simulations, except for BPP where a small number of replicated were removed due to lack of convergence. The dashed lines show the true values in expected number of mutations. The colors show the inference method.

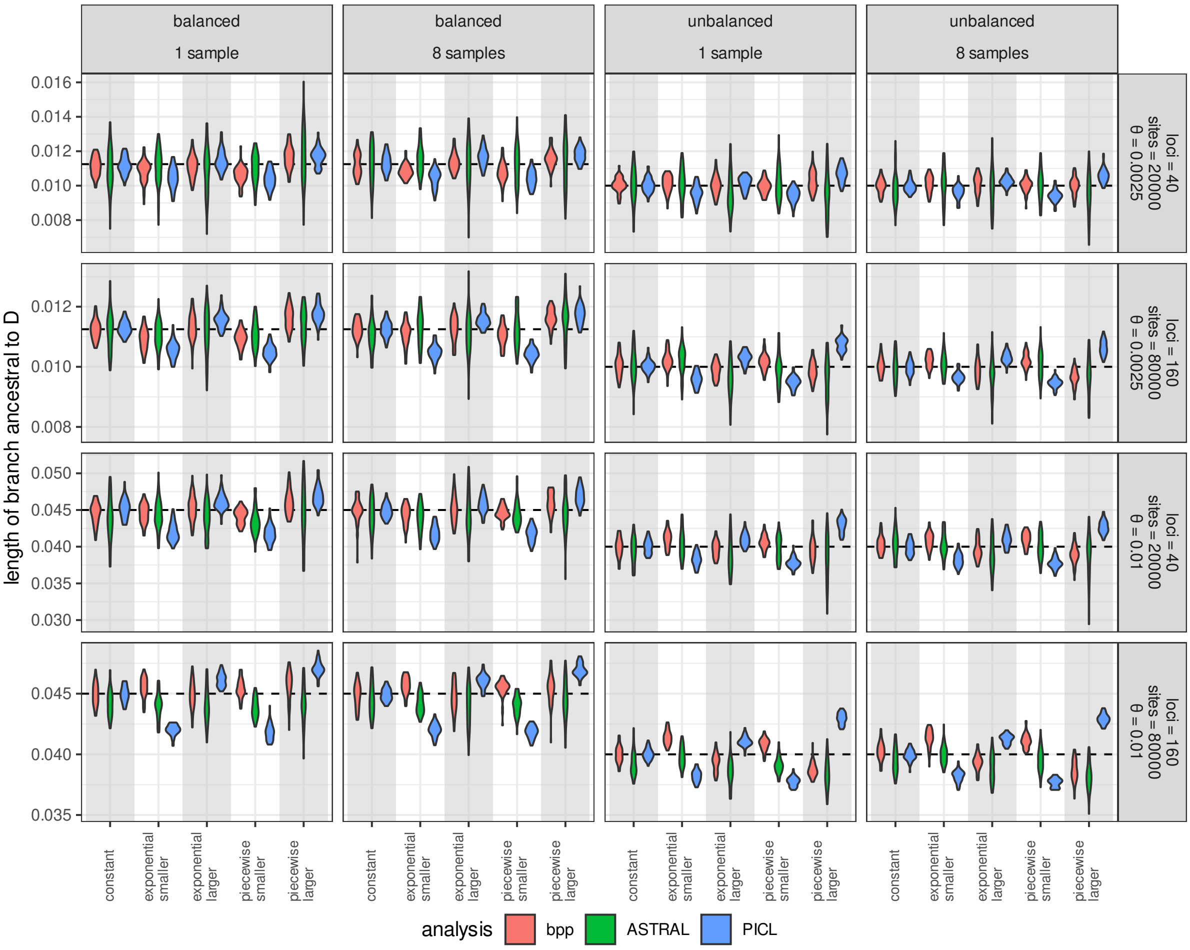


Figure S9: Estimates of the length of the branch ancestral to species D. The columns show the tree topology and the number of samples. The rows show the number of loci, number of sites, and $\theta$. The number of loci does not apply to PICL, as all sites were independent conditional on the species tree. Within each panel, the 5 demographic models are shown on the x-axis. Each violin plot is made the estimates across 50 replicate simulations, except for BPP where a small number of replicated were removed due to lack of convergence. The dashed lines show the true values in expected number of mutations. The colors show the inference method.

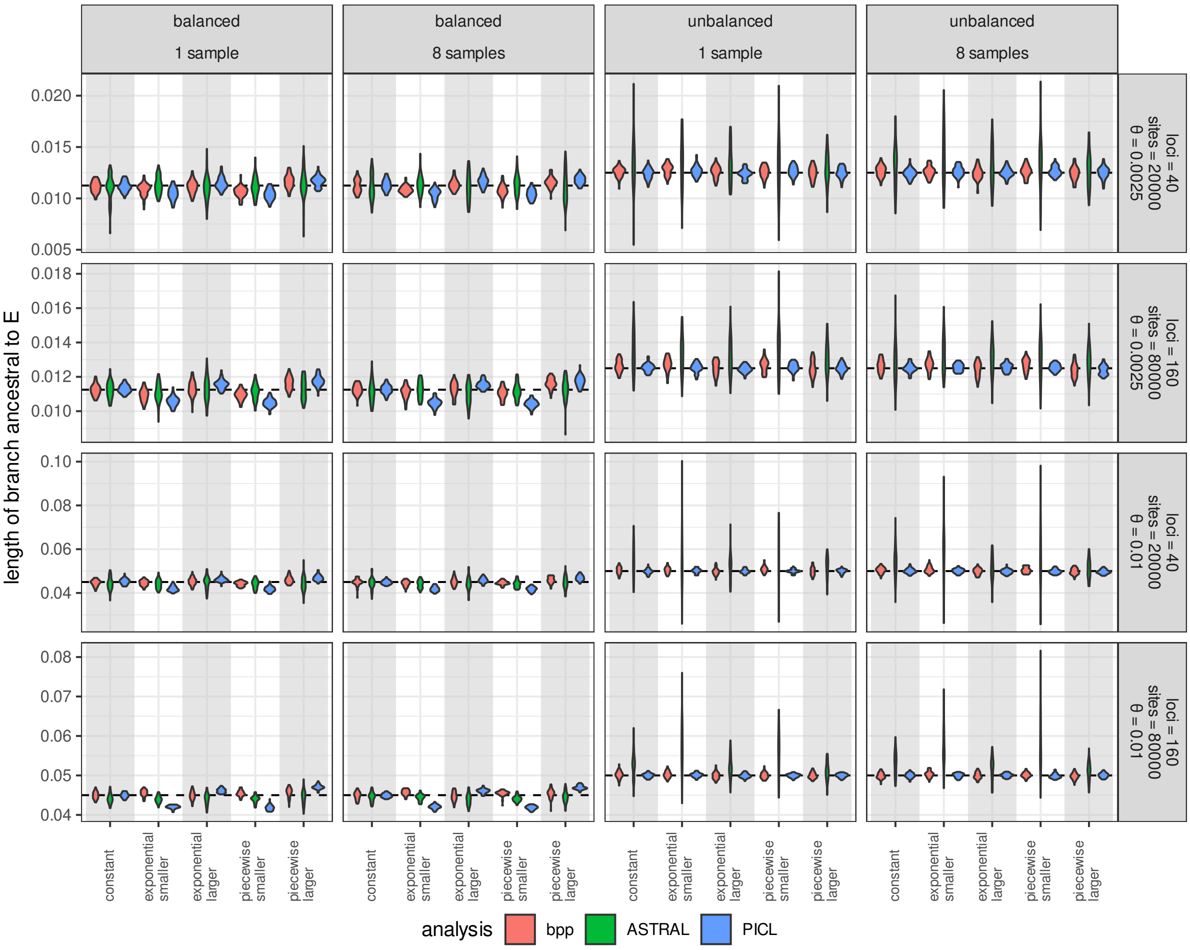


Figure S10: Estimates of the length of the branch ancestral to species E. The columns show the tree topology and the number of samples. The rows show the number of loci, number of sites, and $\theta$. The number of loci does not apply to PICL, as all sites were independent conditional on the species tree. Within each panel, the 5 demographic models are shown on the x-axis. Each violin plot is made the estimates across 50 replicate simulations, except for BPP where a small number of replicated were removed due to lack of convergence. The dashed lines show the true values in expected number of mutations. The colors show the inference method.

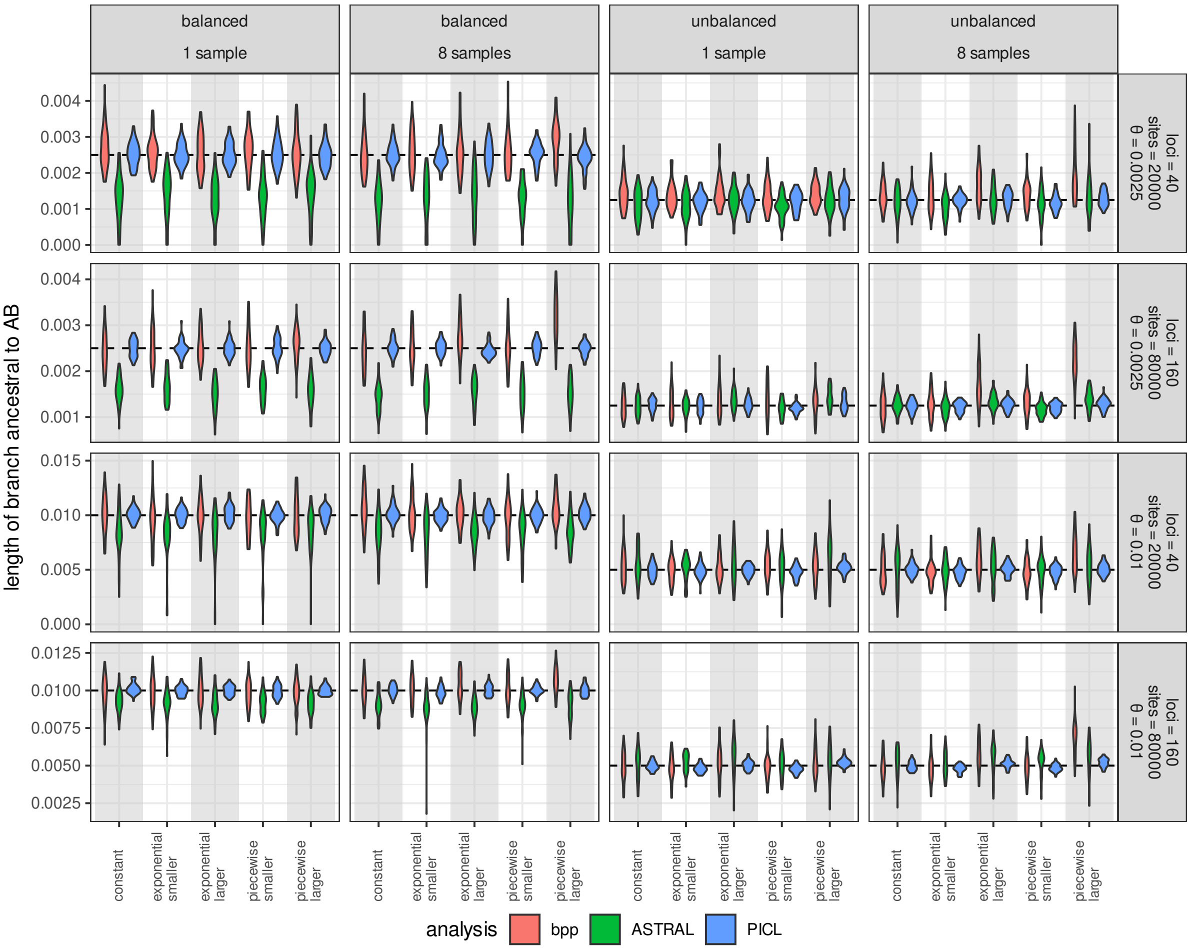


Figure S11: Estimates of the length of the branch ancestral to the common ancestor of AB. The columns show the tree topology and the number of samples. The rows show the number of loci, number of sites, and $\theta$. The number of loci does not apply to PICL, as all sites were independent conditional on the species tree. Within each panel, the 5 demographic models are shown on the x-axis. Each violin plot is made the estimates across 50 replicate simulations, except for BPP where a small number of replicated were removed due to lack of convergence. The dashed lines show the true values in expected number of mutations. The colors show the inference method.

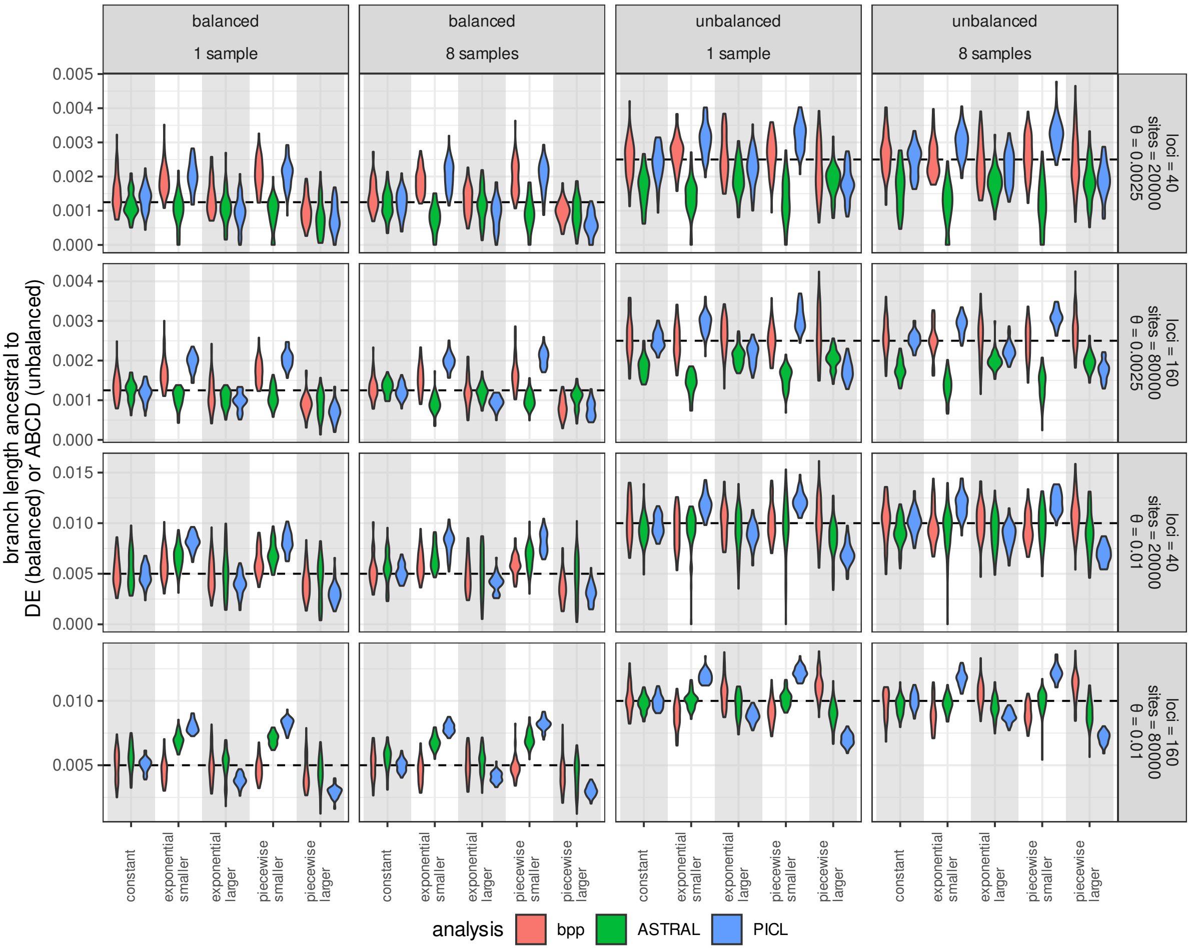


Figure S12: Estimates of the length of the branch ancestral to the common ancestor of DE and ABCD in the balanced and unbalanced trees, respectively. The columns show the tree topology and the number of samples. The rows show the number of loci, number of sites, and $\theta$. The number of loci does not apply to PICL, as all sites were independent conditional on the species tree. Within each panel, the 5 demographic models are shown on the x-axis. Each violin plot is made the estimates across 50 replicate simulations, except for BPP where a small number of replicated were removed due to lack of convergence. The dashed lines show the true values in expected number of mutations. The colors show the inference method.

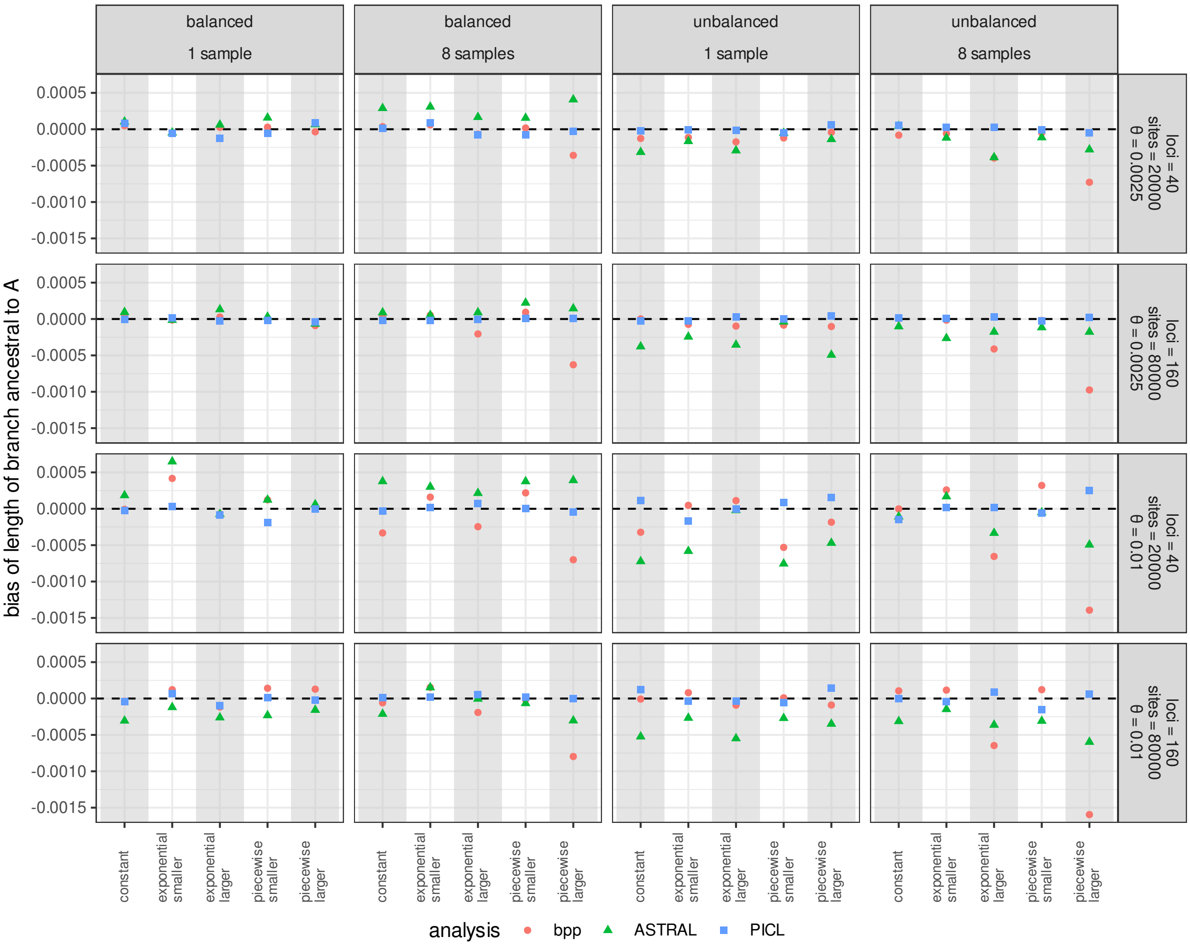


Figure S13: Bias in the length of the branch A. Within a panel, each point is the bias across replicates for a given analysis. The x-axis show the different demographic models, and the y-axis shows the bias in expected number of mutations. The colors and shapes show the analyses. The dashed line show zero bias. The columns show the number of samples and the tree topology. The rows show the number of loci, sites, and $\theta$. The number of loci does not apply to PICL as all sites are independent. The y-axis limits are the same for all panels.

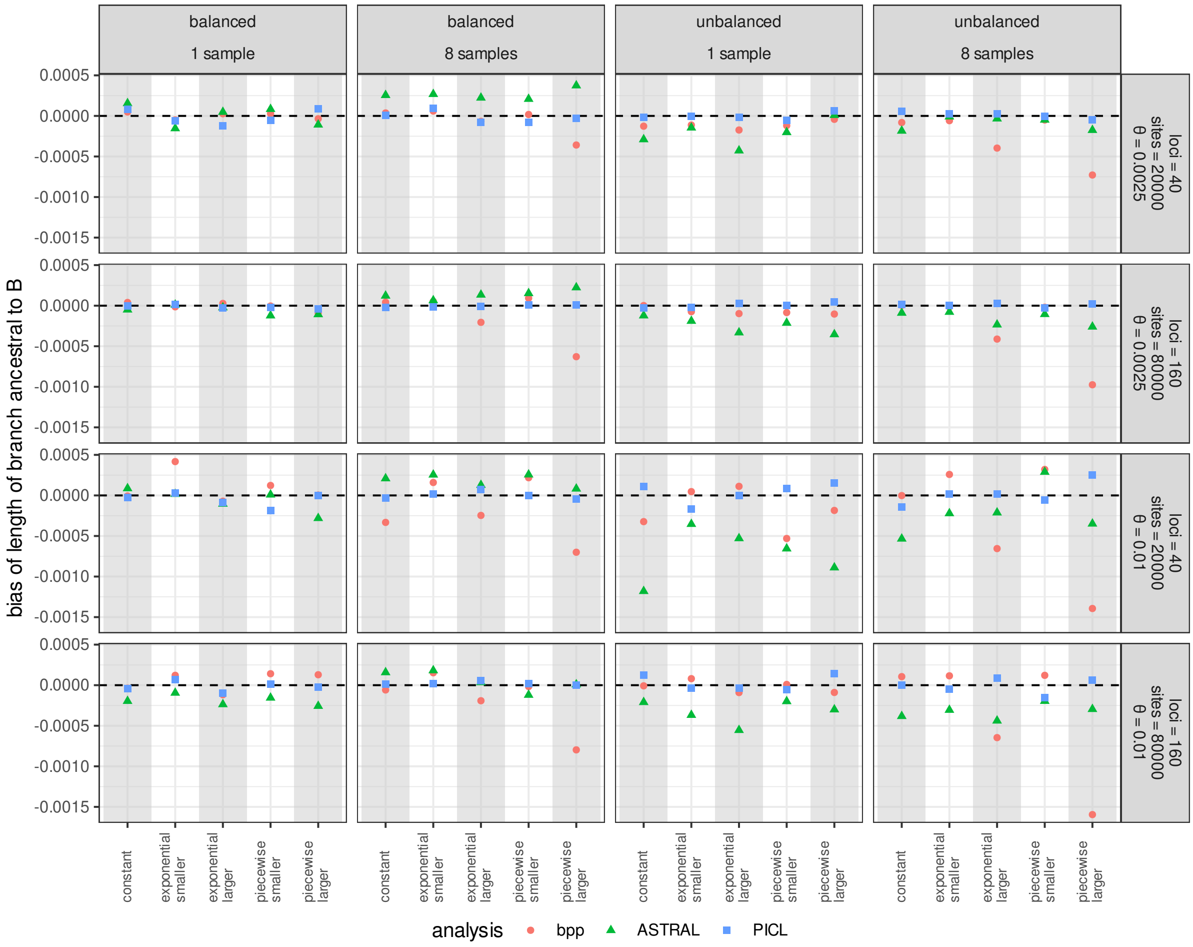


Figure S14: Bias in the length of the branch B. Within a panel, each point is the bias across replicates for a given analysis. The x-axis show the different demographic models, and the y-axis shows the bias in expected number of mutations. The colors and shapes show the analyses. The dashed line show zero bias. The columns show the number of samples and the tree topology. The rows show the number of loci, sites, and $\theta$. The number of loci does not apply to PICL as all sites are independent. The y-axis limits are the same for all panels.

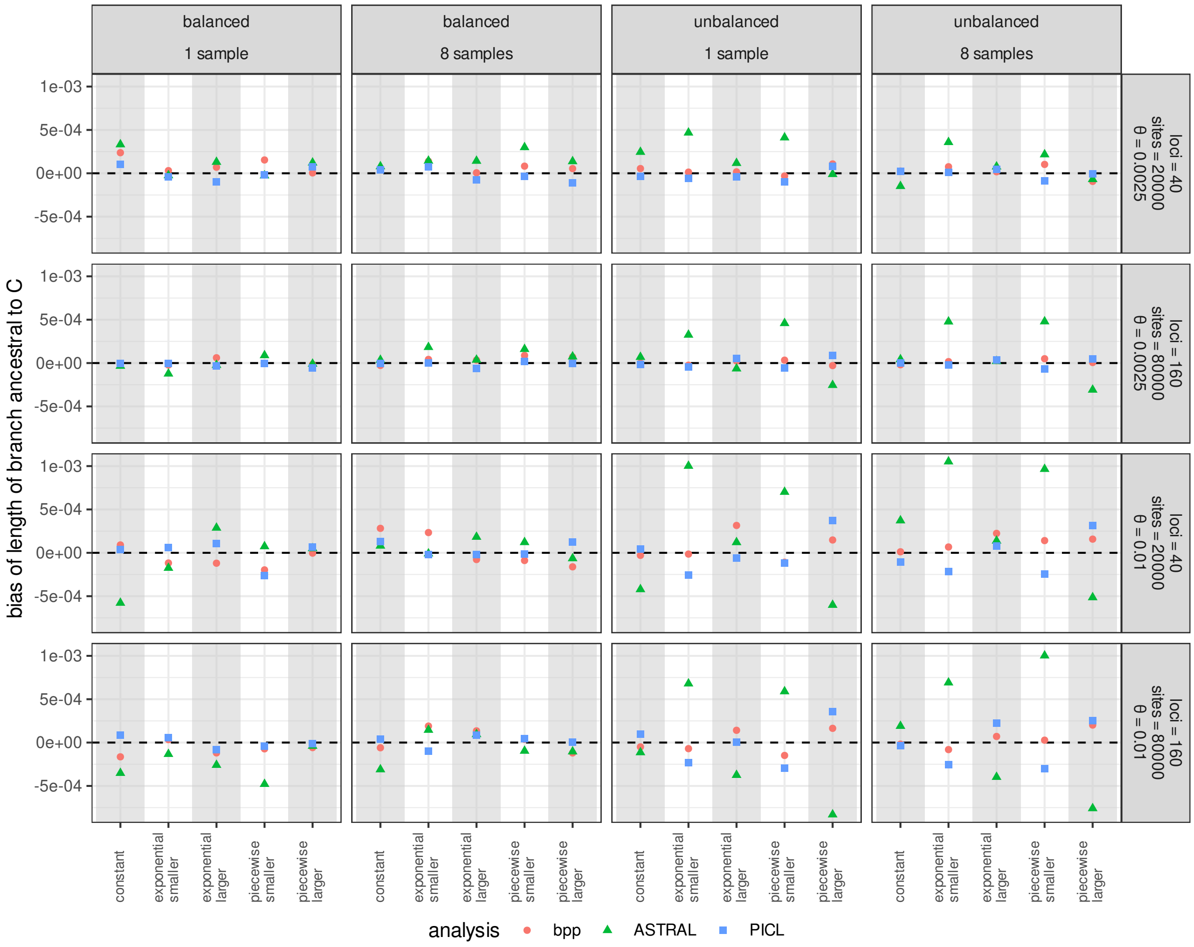


Figure S15: Bias in the length of the branch C. Within a panel, each point is the bias across replicates for a given analysis. The x-axis show the different demographic models, and the y-axis shows the bias in expected number of mutations. The colors and shapes show the analyses. The dashed line show zero bias. The columns show the number of samples and the tree topology. The rows show the number of loci, sites, and $\theta$. The number of loci does not apply to PICL as all sites are independent. The y-axis limits are the same for all panels.

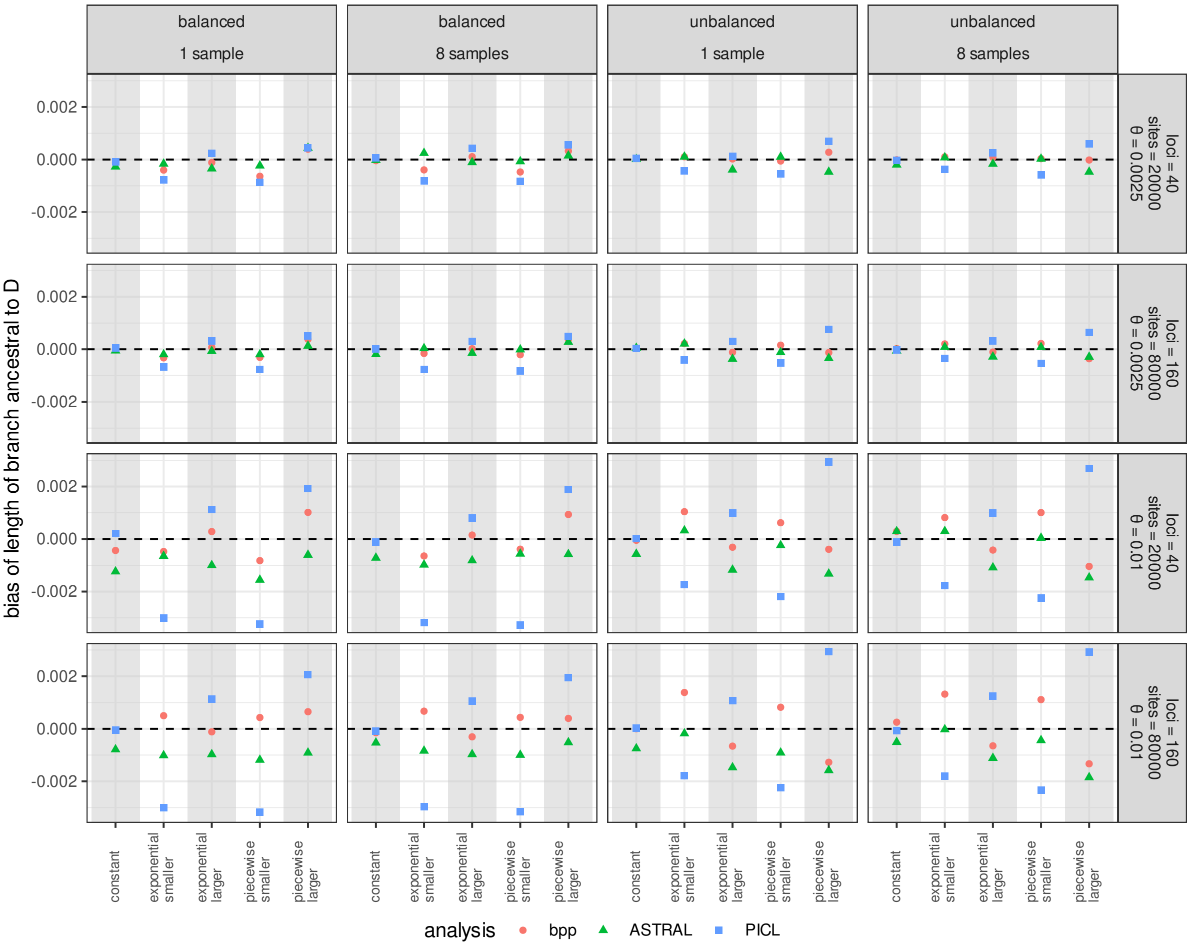


Figure S16: Bias in the length of the branch D. Within a panel, each point is the bias across replicates for a given analysis. The x-axis show the different demographic models, and the y-axis shows the bias in expected number of mutations. The colors and shapes show the analyses. The dashed line show zero bias. The columns show the number of samples and the tree topology. The rows show the number of loci, sites, and $\theta$. The number of loci does not apply to PICL as all sites are independent. The y-axis limits are the same for all panels.

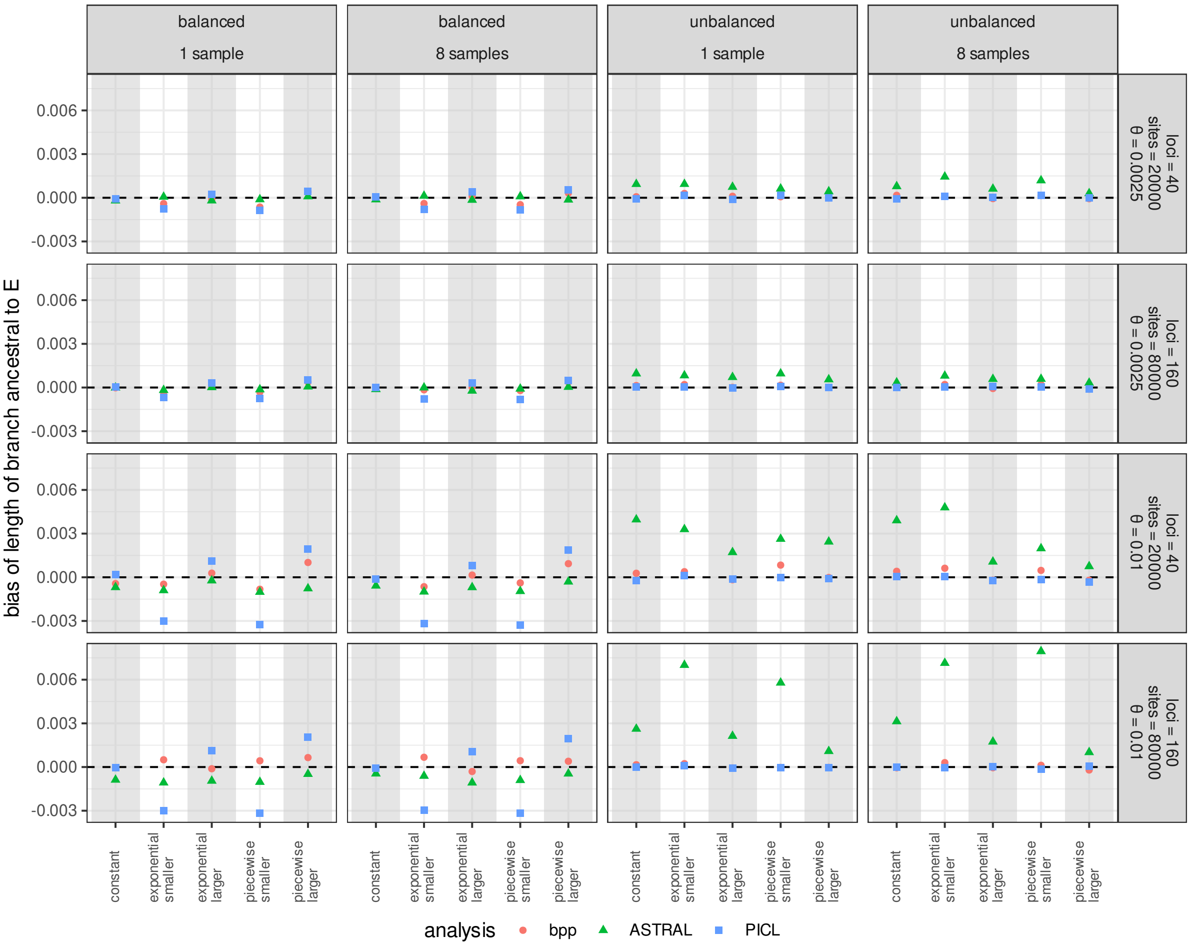


Figure S17: Bias in the length of the branch E. Within a panel, each point is the bias across replicates for a given analysis. The x-axis show the different demographic models, and the y-axis shows the bias in expected number of mutations. The colors and shapes show the analyses. The dashed line show zero bias. The columns show the number of samples and the tree topology. The rows show the number of loci, sites, and $\theta$. The number of loci does not apply to PICL as all sites are independent. The y-axis limits are the same for all panels.

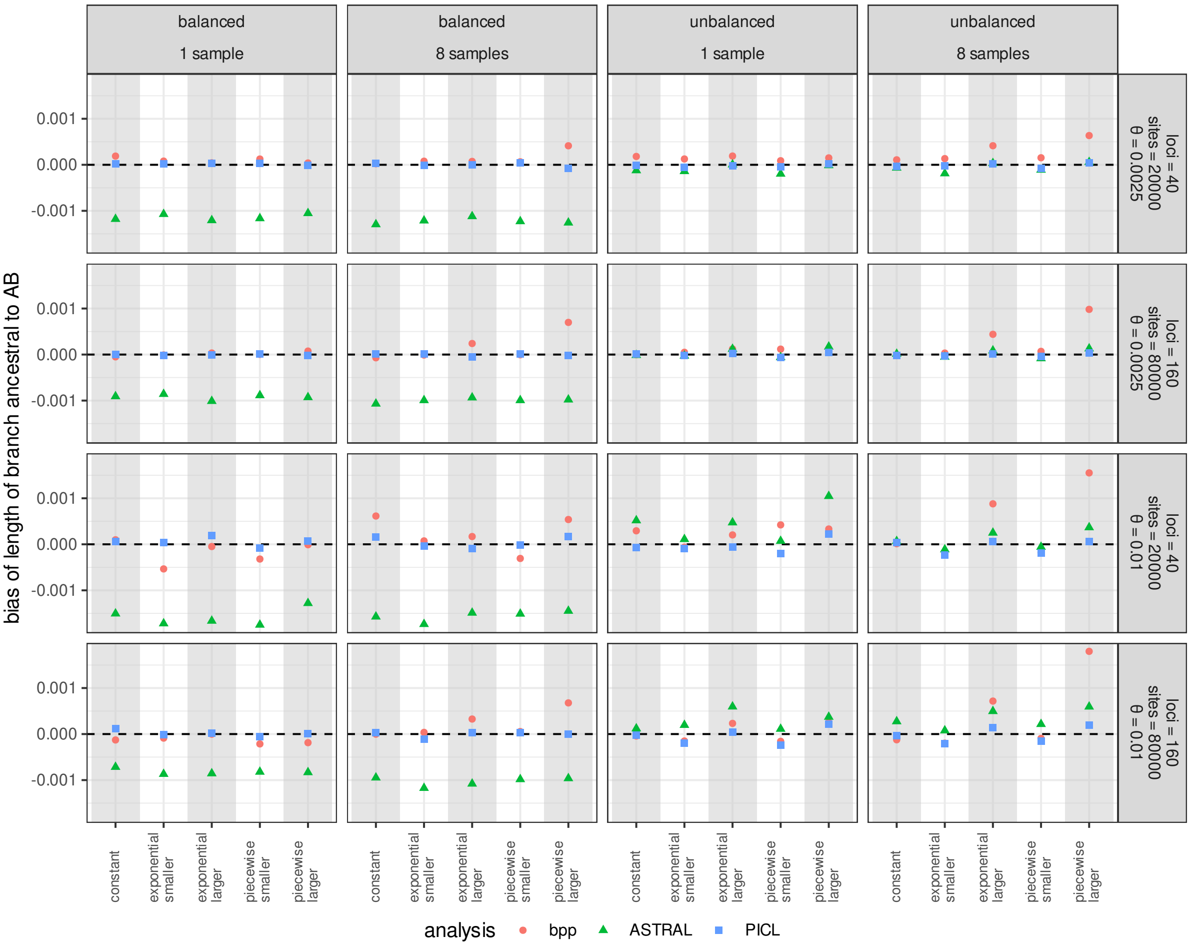



Figure S18: Bias in the length of the branch AB. Within a panel, each point is the bias across replicates for a given analysis. The x-axis show the different demographic models, and the y-axis shows the bias in expected number of mutations. The colors and shapes show the analyses. The dashed line show zero bias. The columns show the number of samples and the tree topology. The rows show the number of loci, sites, and $\theta$. The number of loci does not apply to PICL as all sites are independent. The y-axis limits are the same for all panels.

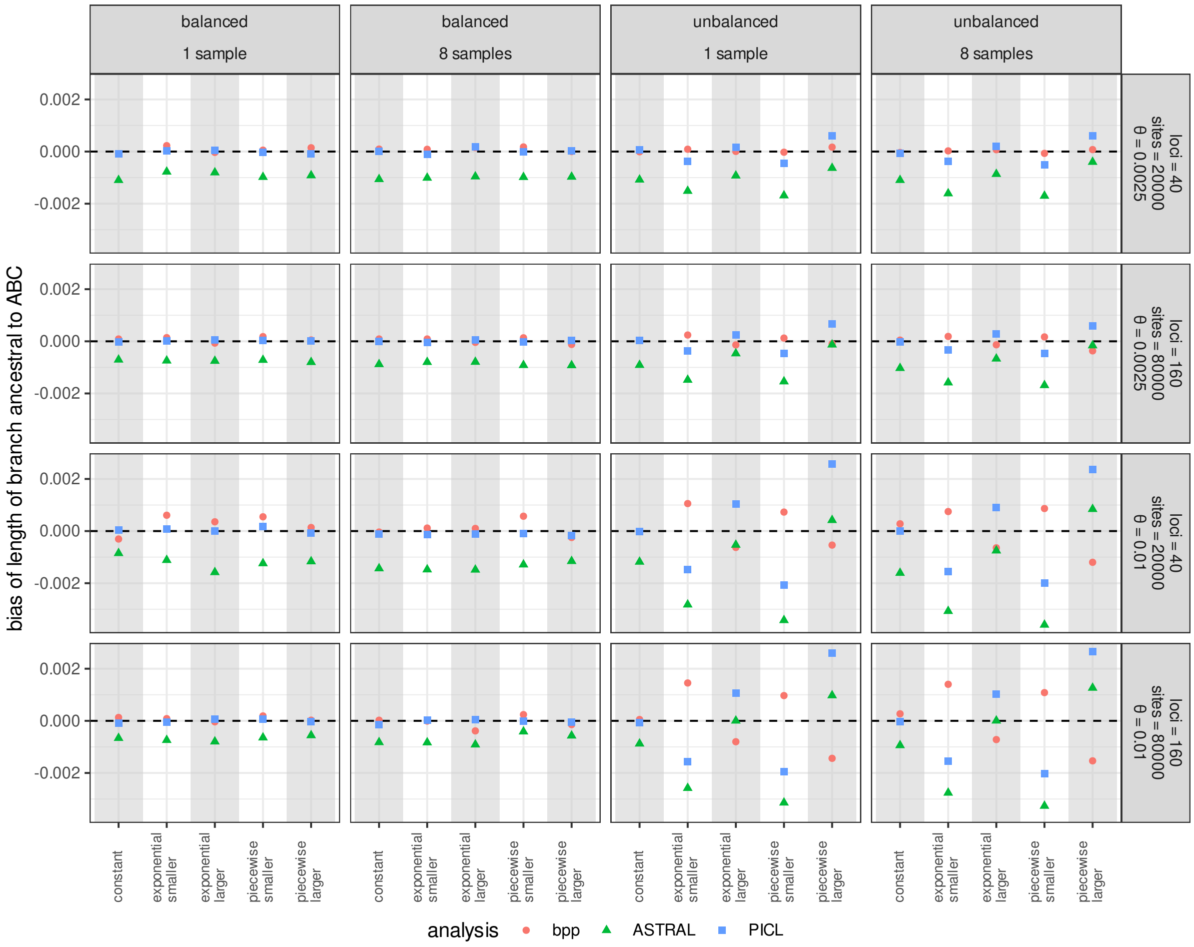



Figure S19: Bias in the length of the branch ABC. Within a panel, each point is the bias across replicates for a given analysis. The x-axis show the different demographic models, and the y-axis shows the bias in expected number of mutations. The colors and shapes show the analyses. The dashed line show zero bias. The columns show the number of samples and the tree topology. The rows show the number of loci, sites, and $\theta$. The number of loci does not apply to PICL as all sites are independent. The y-axis limits are the same for all panels.

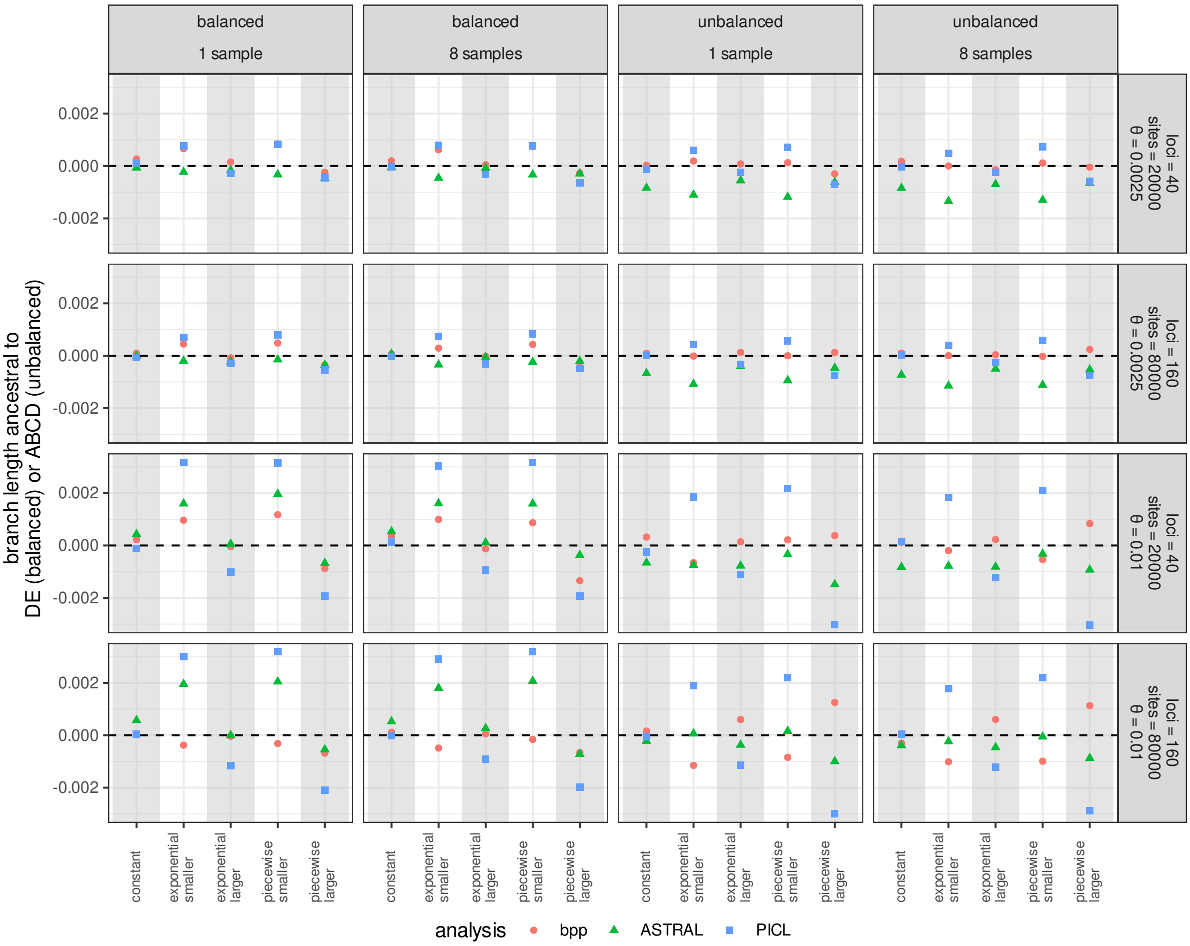


Figure S20: Bias in the length of the branch ABCD (unbalanced tree) and DE (balanced tree). Within a panel, each point is the bias across replicates for a given analysis. The x-axis show the different demographic models, and the y-axis shows the bias in expected number of mutations. The colors and shapes show the analyses. The dashed line show zero bias. The columns show the number of samples and the tree topology. The rows show the number of loci, sites, and $\theta$. The number of loci does not apply to PICL as all sites are independent. The y-axis limits are the same for all panels.

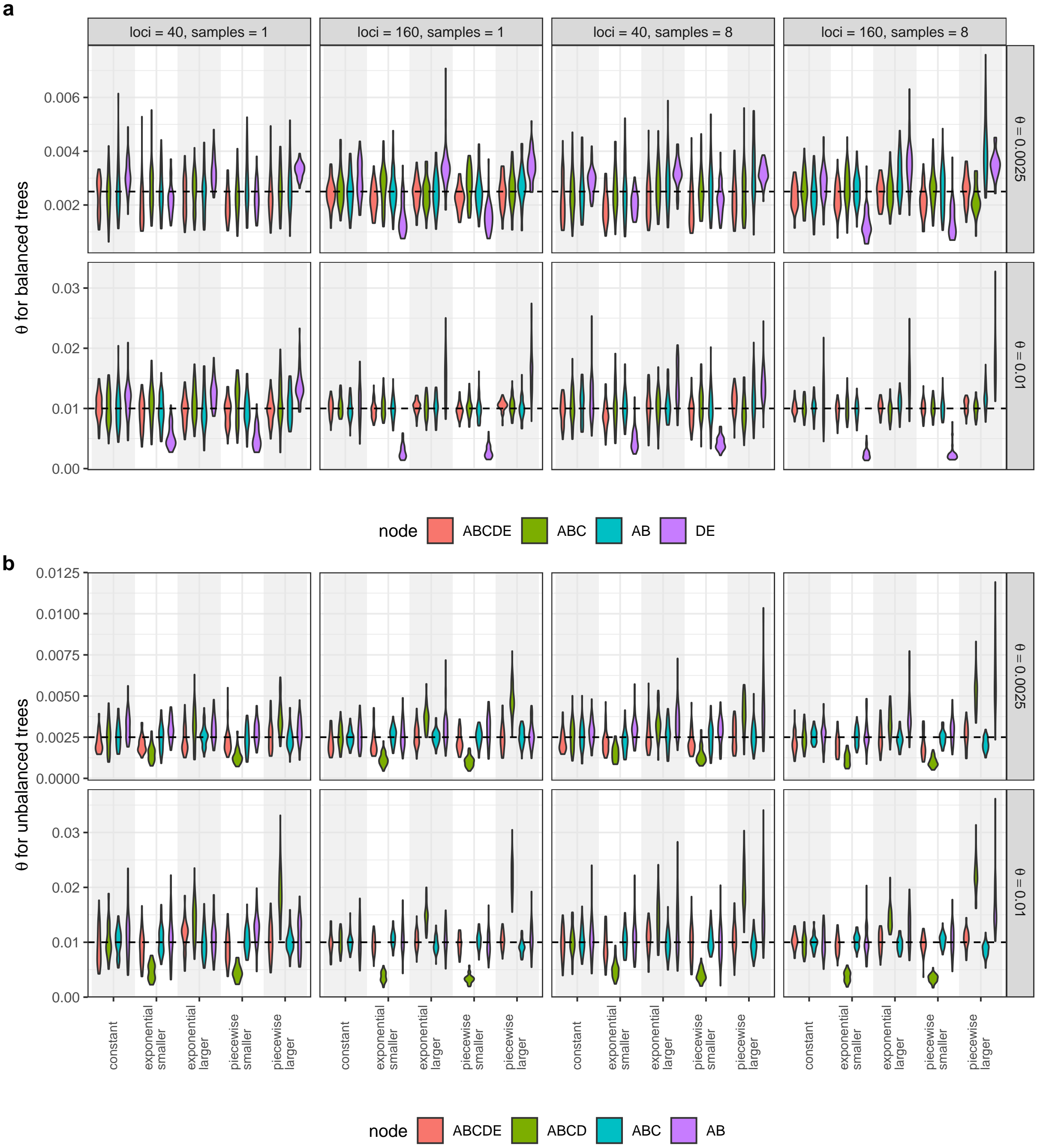


Figure S21: Mean estimates of $\theta$ for internal branches for (a) balanced and (b) unbalanced tree topologies with BPP. Each column shows a combination of the number of loci and number of samples per species. Each row shows the value of $\theta$ for the branches with constant population size. The dashed line shows the value of $\theta$. All of the violin plots with in the same vertical white or gray bars are for the same demographic model. The colors correspond to the branch in the species tree, where the labeling refers to the branch that starts (going backward in time) at the node and ends at the parents of the node label. Each violin plot is made with the mean of the posterior distribution across 50 replicates. In some cases, MCMCs were removed due to lack of convergence, so there are slightly fewer than 50 datasets making up an individual violin plot.

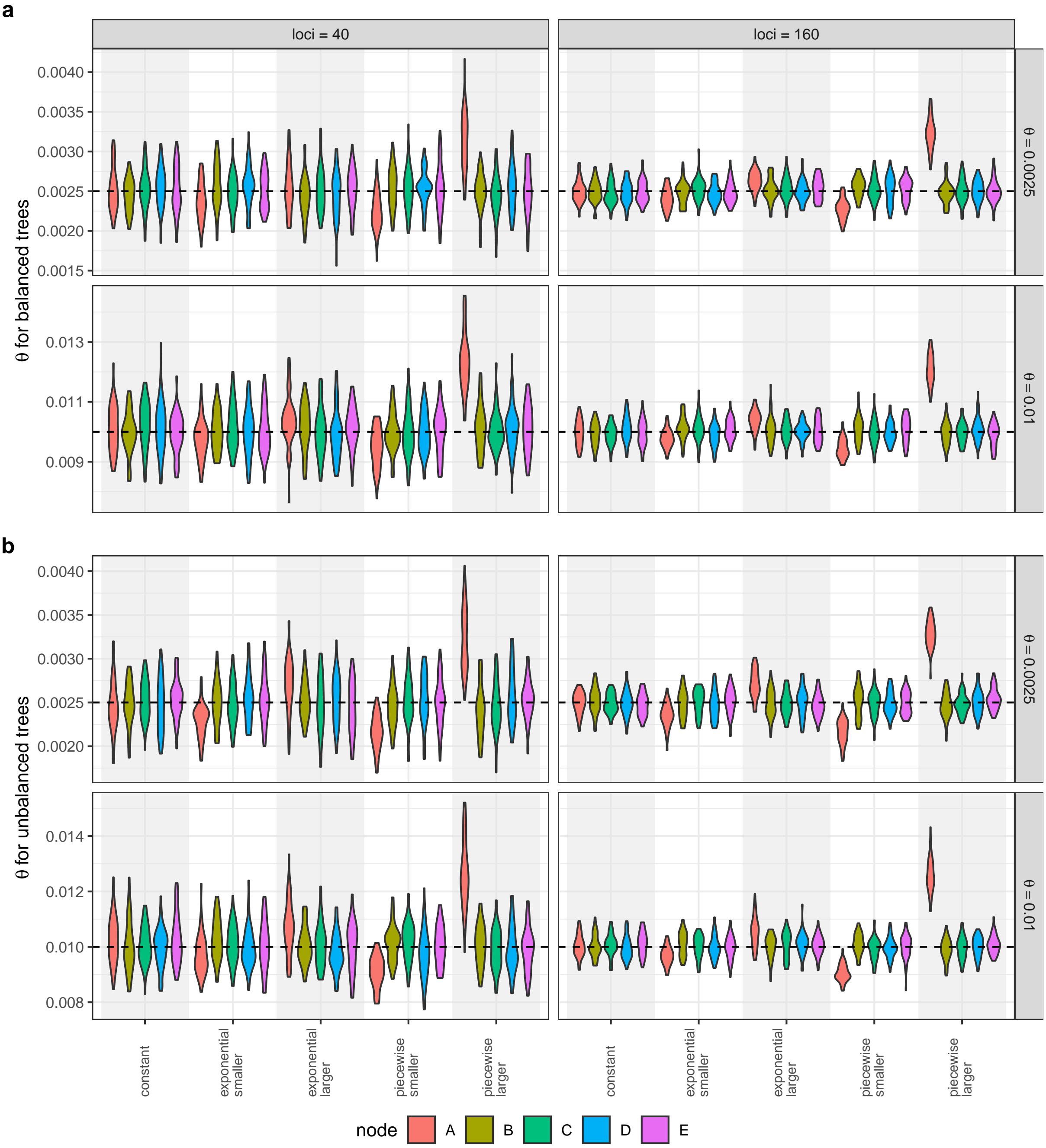


Figure S22: Mean estimates of $\theta$ for tip branches for (a) balanced and (b) unbalanced tree topologies with BPP. Each column shows the number of loci. Each row shows the value of $\theta$ for the branches with constant population size. The dashed line shows the value of $\theta$. All of the violin plots with in the same vertical white or gray bars are for the same demographic model. The colors correspond to the branch in the species tree. Each violin plot is made with the mean of the posterior distribution across 50 replicates. In some cases, MCMCs were removed due to lack of convergence, so there are slightly fewer than 50 datasets making up an individual violin plot. Only analyses with multiple samples per species estimate the tip $\theta$s, so all datasets have 8 samples per species. The datasets with 1 sample per species are not included.

| topology | theta | demographic model | loci | samples | coverage |
|---|---|---|---|---|---|
| balanced | 0.0025 | constant | 160 | 1 | 0.991 |
| balanced | 0.0025 | constant | 160 | 8 | 0.996 |
| balanced | 0.0025 | constant | 40 | 1 | 0.918 |
| balanced | 0.0025 | constant | 40 | 8 | 0.952 |
| balanced | 0.0025 | exponential larger | 160 | 1 | 0.98 |
| balanced | 0.0025 | exponential larger | 160 | 8 | 0.999 |
| balanced | 0.0025 | exponential larger | 40 | 1 | 0.809 |
| balanced | 0.0025 | exponential larger | 40 | 8 | 0.854 |
| balanced | 0.0025 | exponential smaller | 160 | 1 | 0.958 |
| balanced | 0.0025 | exponential smaller | 160 | 8 | 0.998 |
| balanced | 0.0025 | exponential smaller | 40 | 1 | 0.947 |
| balanced | 0.0025 | exponential smaller | 40 | 8 | 0.969 |
| balanced | 0.0025 | piecewise larger | 160 | 1 | 0.982 |
| balanced | 0.0025 | piecewise larger | 160 | 8 | 0.907 |
| balanced | 0.0025 | piecewise larger | 40 | 1 | 0.864 |
| balanced | 0.0025 | piecewise larger | 40 | 8 | 0.772 |
| balanced | 0.0025 | piecewise smaller | 160 | 1 | 1 |
| balanced | 0.0025 | piecewise smaller | 160 | 8 | 1 |
| balanced | 0.0025 | piecewise smaller | 40 | 1 | 0.976 |
| balanced | 0.0025 | piecewise smaller | 40 | 8 | 0.964 |
| balanced | 0.01 | constant | 160 | 1 | 1 |
| balanced | 0.01 | constant | 160 | 8 | 1 |
| balanced | 0.01 | constant | 40 | 1 | 0.986 |
| balanced | 0.01 | constant | 40 | 8 | 0.986 |
| balanced | 0.01 | exponential larger | 160 | 1 | 1 |
| balanced | 0.01 | exponential larger | 160 | 8 | 1 |
| balanced | 0.01 | exponential larger | 40 | 1 | 0.955 |
| balanced | 0.01 | exponential larger | 40 | 8 | 0.96 |
| balanced | 0.01 | exponential smaller | 160 | 1 | 0.998 |
| balanced | 0.01 | exponential smaller | 160 | 8 | 0.996 |
| balanced | 0.01 | exponential smaller | 40 | 1 | 0.998 |
| balanced | 0.01 | exponential smaller | 40 | 8 | 0.996 |
| balanced | 0.01 | piecewise larger | 160 | 1 | 1 |
| balanced | 0.01 | piecewise larger | 160 | 8 | 0.967 |
| balanced | 0.01 | piecewise larger | 40 | 1 | 0.977 |
| balanced | 0.01 | piecewise larger | 40 | 8 | 0.903 |
| balanced | 0.01 | piecewise smaller | 160 | 1 | 0.998 |
| balanced | 0.01 | piecewise smaller | 160 | 8 | 1 |
| balanced | 0.01 | piecewise smaller | 40 | 1 | 0.962 |
| balanced | 0.01 | piecewise smaller | 40 | 8 | 0.989 |
| unbalanced | 0.0025 | constant | 160 | 1 | 1 |
| unbalanced | 0.0025 | constant | 160 | 8 | 0.999 |
| unbalanced | 0.0025 | constant | 40 | 1 | 0.999 |
| unbalanced | 0.0025 | constant | 40 | 8 | 0.999 |
| unbalanced | 0.0025 | exponential larger | 160 | 1 | 0.995 |
| unbalanced | 0.0025 | exponential larger | 160 | 8 | 0.993 |
| unbalanced | 0.0025 | exponential larger | 40 | 1 | 1 |
| unbalanced | 0.0025 | exponential larger | 40 | 8 | 1 |
| unbalanced | 0.0025 | exponential smaller | 160 | 1 | 1 |
| unbalanced | 0.0025 | exponential smaller | 160 | 8 | 1 |
| unbalanced | 0.0025 | exponential smaller | 40 | 1 | 1 |
| unbalanced | 0.0025 | exponential smaller | 40 | 8 | 0.997 |
| unbalanced | 0.0025 | piecewise larger | 160 | 1 | 0.994 |
| unbalanced | 0.0025 | piecewise larger | 160 | 8 | 0.975 |
| unbalanced | 0.0025 | piecewise larger | 40 | 1 | 0.997 |
| unbalanced | 0.0025 | piecewise larger | 40 | 8 | 0.935 |
| unbalanced | 0.0025 | piecewise smaller | 160 | 1 | 1 |
| unbalanced | 0.0025 | piecewise smaller | 160 | 8 | 1 |
| unbalanced | 0.0025 | piecewise smaller | 40 | 1 | 0.989 |
| unbalanced | 0.0025 | piecewise smaller | 40 | 8 | 0.976 |
| unbalanced | 0.01 | constant | 160 | 1 | 1 |
| unbalanced | 0.01 | constant | 160 | 8 | 1 |
| unbalanced | 0.01 | constant | 40 | 1 | 0.995 |
| unbalanced | 0.01 | constant | 40 | 8 | 1 |
| unbalanced | 0.01 | exponential larger | 160 | 1 | 1 |
| unbalanced | 0.01 | exponential larger | 160 | 8 | 1 |
| unbalanced | 0.01 | exponential larger | 40 | 1 | 0.999 |
| unbalanced | 0.01 | exponential larger | 40 | 8 | 0.998 |
| unbalanced | 0.01 | exponential smaller | 160 | 1 | 1 |
| unbalanced | 0.01 | exponential smaller | 160 | 8 | 1 |
| unbalanced | 0.01 | exponential smaller | 40 | 1 | 1 |
| unbalanced | 0.01 | exponential smaller | 40 | 8 | 1 |
| unbalanced | 0.01 | piecewise larger | 160 | 1 | 0.996 |
| unbalanced | 0.01 | piecewise larger | 160 | 8 | 1 |
| unbalanced | 0.01 | piecewise larger | 40 | 1 | 0.996 |
| unbalanced | 0.01 | piecewise larger | 40 | 8 | 1 |
| unbalanced | 0.01 | piecewise smaller | 160 | 1 | 1 |
| unbalanced | 0.01 | piecewise smaller | 160 | 8 | 1 |
| unbalanced | 0.01 | piecewise smaller | 40 | 1 | 1 |
| unbalanced | 0.01 | piecewise smaller | 40 | 8 | 0.996 |

Table S1: Coverage for topology for BPP. The coverage is the proportion of replicates where the true tree is in the 95% credible set.
